# LAUGH-Claw: An Auditable LLM-Agent Workflow for High-Throughput D-Peptide Candidate Prioritization through a Stereochemistry-Aware Pseudo-Mirror Framework

**DOI:** 10.64898/2026.12.02.770961

**Authors:** Mingjian Zhang, Yang Wang, Jincen Shuai, Shen Rong, Limin Chen, Wenqing Xia, Yunlong Zhou, Min Wu, Yanyan Zheng, Jianwei Shuai

## Abstract

Automated high-throughput prioritization of D-peptide candidates remains limited not only by sparse D-peptide training data, but also by the difficulty of coordinating incompatible computational representations across generative design, stereochemical conversion, ligand construction, affinity-oriented scoring, and quality control. Here, we present LAUGH-Claw, an auditable LLM-agent workflow for high-throughput D-peptide candidate prioritization through a stereochemistry-aware pseudo-mirror strategy without retraining foundation biomolecular models. The term high-throughput denotes automated batch processing of hundreds to thousands of computational hypotheses and does not imply superior computational efficiency. The LLM-agent functions as a workflow control layer rather than as an affinity predictor: it plans and coordinates target preparation, BoltzGen L-peptide precursor generation, sliding-window decomposition, RDKit stereochemical inversion, explicit D-peptide SMILES construction, Boltz2 affinity-oriented ranking, QC filtering, and ranked hypothesis export. BoltzGen, RDKit, and Boltz2 remain the domain-specific computational engines, while LAUGH-Claw contributes state tracking, artifact validation, rerunnable command templates, failure-aware filtering, and provenance records across the multi-stage pipeline. Across NDUFA9, NOTCH1, and the 2VSM Nipah virus attachment glycoprotein/ephrin-B2 interface, the workflow generated 1,007 raw D-peptide candidate records and retained 897 QC-filtered entries for target-dependent landscape analysis. NDUFA9 and NOTCH1 were treated as lead-peptide-referenced systems, whereas 2VSM was used as a viral protein-protein interaction benchmark. The resulting libraries showed target-dependent predicted nominal IC50 distributions, sequence-sensitive enrichment, interpretable physicochemical trends, ablation-based calibration behavior, and hypothesis-generating pocket poses. These outputs are reported as computational prioritization evidence, not as experimentally validated binding outcomes. The small retrospective benchmark using natural L-peptides provides limited support for within-target relative ranking but does not validate absolute affinity calibration or D-peptide potency. The demonstrated contribution of LAUGH-Claw is feedback-dependent workflow orchestration and provenance management, with automation, traceability, and rerunnable artifacts as workflow features; comparative superiority in speed, reliability, reproducibility, or cost over conventional workflow systems remains untested.

**Key Points:** LAUGH-Claw is introduced as an auditable LLM-agent workflow that converts a heterogeneous D-peptide prioritization protocol into a stateful, rerunnable scientific skill for automated computational batch processing.

The demonstrated contribution of LAUGH-Claw is feedback-dependent workflow orchestration and provenance management; comparative superiority over conventional workflow systems remains untested.

The pseudo-mirror route links BoltzGen L-compatible precursor generation, sliding-window decomposition, RDKit stereochemical inversion, explicit D-peptide SMILES construction, and Boltz2 affinity-oriented ranking without using the LLM-agent as an independent predictor.

Across NDUFA9, NOTCH1, and 2VSM, the workflow generated 1,007 raw D-peptide candidate records and retained 897 QC-filtered entries. Stage-wise accounting distinguishes candidate-generation and affinity-analysis records; the three displayed pose examples per target are illustrations, not reconstructed quantitative pose-QC pass counts.

The ranked peptides are reported as experimentally testable D-peptide hypotheses; demonstrated workflow features include automation, traceability, rerunnable artifacts, and auditability, while comparative superiority over manual or non-LLM workflows remains untested.

## INTRODUCTION

AI-based biomolecular modeling has changed how protein and peptide hypotheses are generated, ranked, and structurally interpreted.[1–6] At the same time, drug-discovery workflows increasingly depend on scalable candidate generation, standardized scoring, and reproducible triage rather than one-off manual modeling.[7–8] Recent AI-enabled biomedical studies illustrate how automated workflows can support biological interpretation when their assumptions are stated clearly. Examples include structural-prior learning and omics-scale compression,[9–12] organ-on-chip and responsive biomaterial systems,[13–14] and extracellular-vesicle targeting or pseudovirus-based antibody assays.[15–17] Most of these developments, however, still operate in design spaces dominated by natural L-amino-acid representations.

D-peptides are useful scaffolds because retro-inverso and mirror-image design studies have shown that all-D or mirror-image ligands can mimic peptide recognition while changing proteolytic susceptibility.[18–20] D-peptide ligands have also been explored against protein-protein interaction targets such as p53-MDM2, HIV-1 entry, and PD-1/PD-L1,[21–23] while peptide therapeutics and mirror-image protein synthesis provide a broader drug-discovery context.[24–28] For that reason, D-peptides are relevant as ligand hypotheses for viral interfaces, oncogenic signaling proteins, and shallow or extended binding sites. What remains missing is a practical route for generating and filtering D-peptide candidates at high throughput. This motivates automated computational batch processing with consistent representations and retained provenance, without implying a demonstrated efficiency advantage over other workflows.

The bottleneck is not only model size or model capacity. It is also stereochemistry. A D-peptide cannot be obtained simply by renaming an L-peptide sequence, because inversion changes conformational preference, ligand geometry, and the way the peptide representation is interpreted by a scoring model. Building a dedicated D-peptide foundation model is also difficult at present, since available D-peptide structural and binding data are far more limited than natural protein and peptide datasets. A practical computational approach must therefore borrow useful priors from L-trained models while still producing chemically explicit D-peptide inputs for the final scoring stage.

The pseudo-mirror idea provides one way to bridge this gap. Design information can first be generated in an L-compatible representation and then converted into D-peptide candidates through explicit stereochemical inversion. We do not present the pseudo-mirror principle itself as a new stereochemical concept. The contribution here is to operationalize it as an LLM-agent-managed scientific workflow that coordinates representation changes, executable tool calls, file-level provenance, QC gates, and rerunnable outputs across L-trained generation, RDKit-based stereochemical conversion, and Boltz2 affinity-oriented scoring.

In this study, we introduce LAUGH-Claw, an auditable LLM-agent workflow that implements a stereochemistry-aware pseudo-mirror strategy for AI-assisted D-peptide candidate prioritization. The LLM-agent is not used as a direct affinity predictor or as an unconstrained molecule generator. Instead, it acts as a workflow control plane that coordinates target preparation, L-compatible peptide precursor generation, sliding-window extraction, stereochemical conversion, ligand-representation construction, affinity-oriented scoring, QC filtering, and ranked hypothesis export. This framing is central to the study: the AI contribution is the agentic organization of a multi-tool scientific protocol into a transparent, reproducible, and auditable workflow, while BoltzGen, RDKit, and Boltz2 remain the domain-specific computational engines. The overall LAUGH-Claw pseudo-mirror workflow is summarized in Figure 1. To examine whether the workflow behaves consistently across different interface types, we applied it to three structurally distinct targets. NDUFA9 (UniProt Q16795) was used as a mitochondrial Complex I-associated metabolic protein case; Complex I deficiency and NDUFA9 assembly studies support its mitochondrial context.[29–30] Its relevance to tumor metabolism is informed by mitochondrial cancer-biology studies.[31–32] NOTCH1 (UniProt P46531) represents an extended polar regulatory interface involved in oncogenic signaling. Activating NOTCH1 mutations are strongly linked to T-cell acute lymphoblastic leukemia,[33] while structural and therapeutic studies define the regulatory-interface context.[34–36] Broader clinical context for childhood acute lymphoblastic leukemia is provided by global treatment studies.[37] NDUFA9 and NOTCH1 were therefore treated as lead-peptide-referenced targets: their available L-peptide precursor or lead-peptide information was used as the comparison layer for evaluating whether LAUGH-Claw-derived D-peptide candidates occupied related pocket regions. The third target, 2VSM, is a structurally characterized Nipah virus attachment glycoprotein/ephrin-B2 interface used as a newly introduced viral PPI benchmark for this workflow.[38] Because Nipah virus is considered a high-consequence zoonotic pathogen, 2VSM provides a biologically relevant viral entry-interface benchmark for testing workflow generalizability beyond lead-peptide-referenced systems. The three target systems and their interface architectures are summarized in Figure 2. The study asks whether LAUGH-Claw can build ranked D-peptide libraries, preserve chemically explicit stereochemistry through automated representation changes, report stage-wise screening attrition, analyze target-dependent predicted affinity landscapes, recover sequence and physicochemical signatures, support ablation-based interpretation, and produce experimentally testable D-peptide candidate and pose hypotheses. The manuscript is therefore framed as a reproducible agentic computational workflow study, not as definitive experimental evidence of binding or activity.

**Figure 1.**
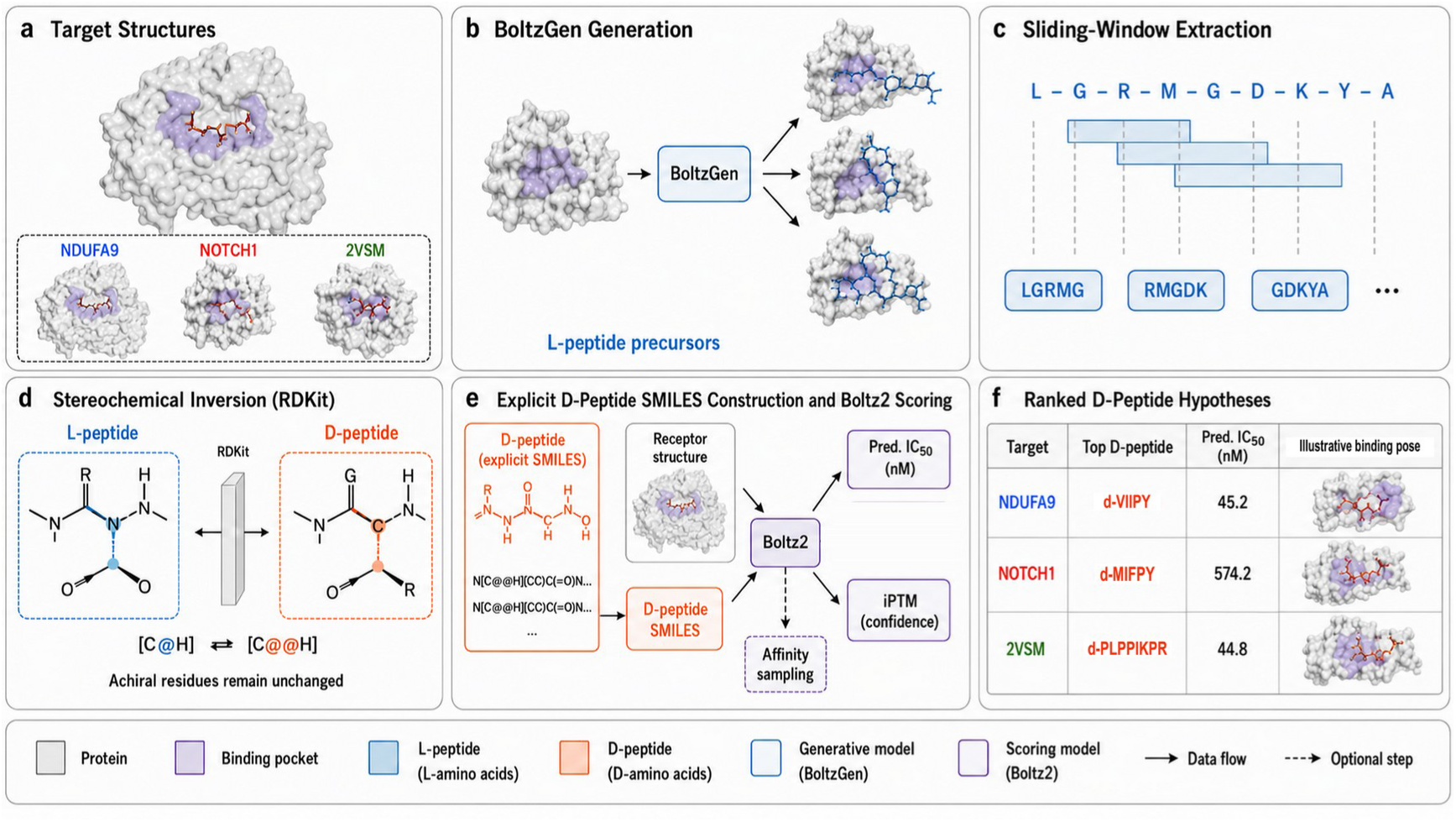
LAUGH-Claw as an auditable LLM-agent workflow for high-throughput D-peptide candidate prioritization. (a) The agent organizes target structures, pocket definitions, and disease- or biology-relevant target context. (b) BoltzGen generates L-peptide precursor information in an L-compatible design space. (c) Candidate regions are decomposed through sliding-window extraction with recorded window length and stride. (d) RDKit performs stereochemical inversion of defined chiral centers while preserving achiral residues. (e) Explicit D-peptide SMILES are constructed and passed with receptor structures to Boltz2 for affinity-oriented scoring. (f) The agent applies representation and sequence-level affinity QC gates, records candidate attrition, and exports ranked D-peptide hypotheses for downstream interpretation. Gray denotes receptor protein, lavender denotes the binding pocket, cyan denotes L-peptide precursor context, orange denotes designed D-peptide candidates, and arrows indicate data flow between generation, stereochemical conversion, scoring, QC, and export modules. Predicted IC50 values are model-derived estimates used for prioritization.

**Figure 2.**
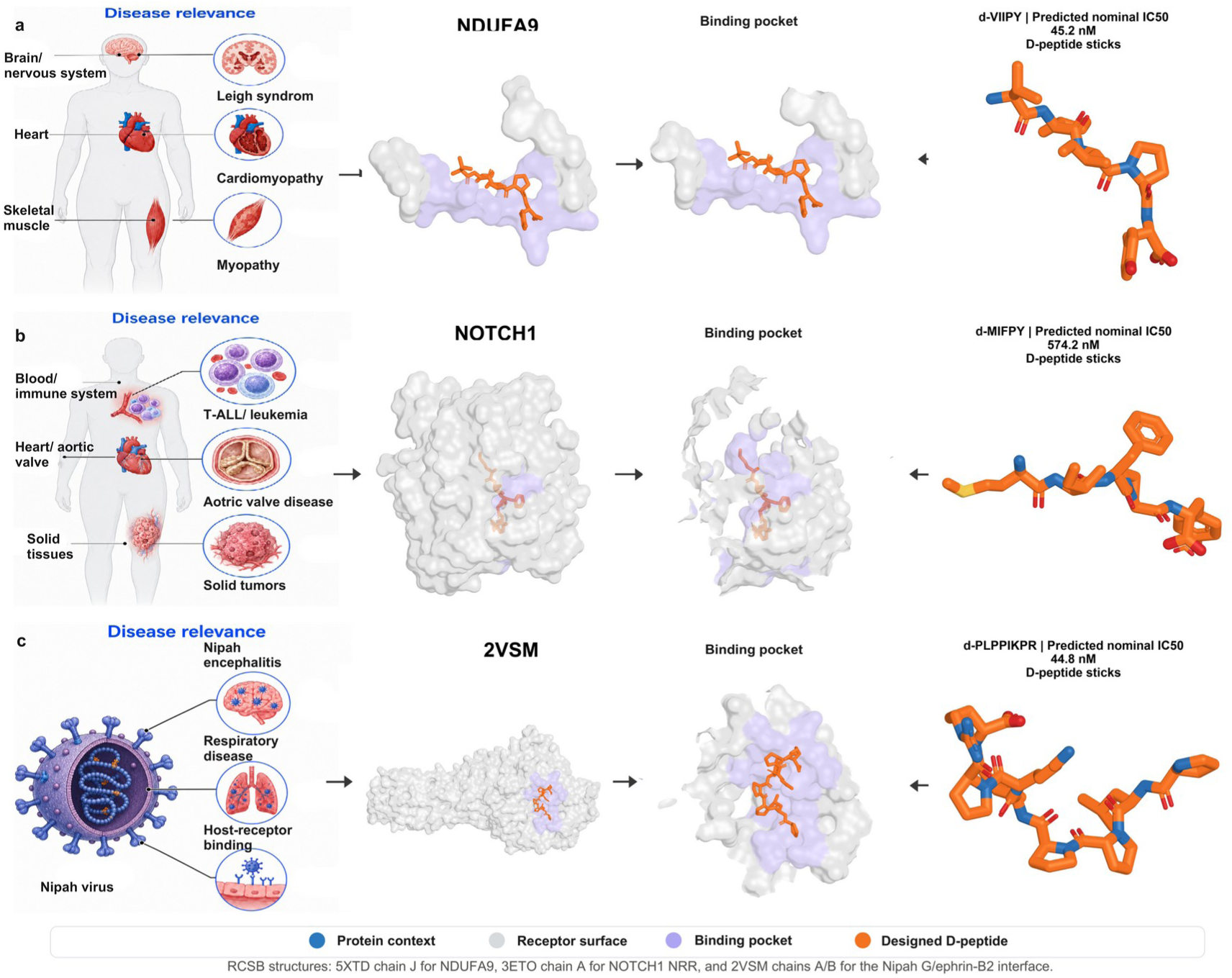
Target diversity and interface architecture across the three benchmark systems. (a) NDUFA9 represents a shallow hydrophobic groove-like interface. (b) NOTCH1 represents an extended polar regulatory interface. (c) 2VSM represents the Nipah virus attachment glycoprotein/ephrin-B2 viral PPI pocket. The left column provides disease- or biological-relevance context for each target system. Each panel shows receptor surface context, the highlighted local pocket, and an illustrative predicted D-peptide pose. Light gray denotes receptor surface, lavender denotes pocket residues, and orange denotes the designed D-peptide candidate. The representative candidates shown are d-VIIPY for NDUFA9, d-MIFPY for NOTCH1, and d-PLPPIKPR for 2VSM; these are predicted pose hypotheses rather than experimentally established pose assignments. These interface classifications provide structural context and are not presented as experimentally established explanations for the target-dependent scoring distributions.

## METHODS

### 2.1. LLM-Agent Controller for Adaptive Scientific Orchestration

LAUGH-Claw introduces an LLM-assisted control layer for coordinating the heterogeneous representation changes required in stereochemistry-aware D-peptide prioritization. Rather than replacing domain-specific biomolecular models, the controller operates above BoltzGen, RDKit, Boltz2, and deterministic Python routines, which remain responsible for peptide generation, stereochemical construction, affinity-oriented scoring, and numerical analysis, respectively. The role of the LLM is therefore decision-oriented rather than predictive: given the scientific objective, available artifacts, and tool feedback, it selects the next executable action and determines whether the workflow should proceed, request additional validation, adapt an interface, or terminate with an unresolved failure. The workflow was operated through Claude Code on a cloud server. Retained project records indicate MiniMax M2.7 as the nominal backend for the original study, although this assignment could not be independently verified for every run; a separately recorded recovery demonstration performed during revision used Kimi-K3 with Claude Code 2.1.252 and was not used to generate the original scientific results.

The controller was guided by high-level task instructions rather than by a fully enumerated execution tree. In methodological terms, these instructions required the agent to inspect the current project context and available inputs, execute the requested scientific task with the supplied tools, evaluate outputs and reported errors before proceeding, and report unresolved failures. Workflow state was externalized through persistent scientific artifacts, including inputs, intermediate molecular representations, scoring and QC outputs, and execution records. Collectively, these artifacts represented what had been generated, which validation criteria had been satisfied, and which steps remained unresolved, allowing subsequent decisions to depend on the current computational evidence rather than solely on conversational context. This file-based representation is used here as the observable workflow state and does not imply that a single structured state registry was continuously updated after every action.

For example, a retained operator-submitted instruction for an NDUFA9 test explicitly requested: “first check if the input data file exists”, followed by “Then do a dry-run test of config1 for NDUFA9 with just 2 sequences to verify the pipeline works” and “Report any errors.” These excerpts illustrate the high-level instruction style used to define preflight validation, limited test execution, and failure reporting without enumerating every downstream tool action. The retained history establishes these as submitted instructions but does not establish whether their wording originated with the operator or an upstream conversational assistant.

A retained NDUFA9 parsing episode illustrates this feedback-dependent coordination. During a small-scale pipeline test, execution returned a KeyError for the expected sequence field, indicating an incompatibility between the submitted representation and the parser expected by the installed tool. The subsequent LLM-assisted response interpreted the failure as an input-schema problem and formulated a recovery sequence: inspect the expected representation, reformulate the input accordingly, and validate the correction on a limited test before resuming broader execution. The scientific calculation itself was not replaced by the LLM; the contribution of the language model was to translate tool-level feedback into an appropriate next computational action. Because the historical record does not establish fully autonomous recovery by the executing Claude Code instance, we treat this case as evidence of LLM-assisted decision formation rather than unassisted autonomy. A separately recorded interface-mismatch experiment performed during revision provided a controlled example of the same mechanism but was not used as evidence for the original biological results.

The distinction between LAUGH-Claw and a purely static workflow therefore concerns how subsequent actions are selected when task descriptions, intermediate artifacts, or tool feedback fall outside branches explicitly encoded in advance. Once all execution paths and exceptions are known, a conventional script can reproduce the same deterministic scientific calculations and may be preferable for simplicity and efficiency. In LAUGH-Claw, the LLM instead provides a semantic control mechanism that maps previously unspecified feedback onto subsequent executable actions while leaving the underlying scientific computations to reproducible domain tools. Equivalent behavior could in principle be implemented in a sufficiently comprehensive rule-based workflow manager. Accordingly, the present study does not claim superior speed, reliability, reproducibility, or cost relative to manual execution or non-LLM orchestration. Its demonstrated contribution is feedback-dependent workflow orchestration and provenance management across this multi-stage workflow; matched comparisons with manual and alternative orchestration systems remain necessary to quantify any incremental operational benefit.

### 2.2. Target Selection and Structural Preparation

We selected NDUFA9, NOTCH1, and the Nipah virus attachment glycoprotein/ephrin-B2 interface represented by 2VSM to cover three different interface architectures: a shallow hydrophobic groove, an extended polar regulatory interface, and a viral PPI-associated pocket. NDUFA9 and NOTCH1 were used as lead-peptide-referenced systems because L-peptide precursor or lead-peptide information was available for same-pocket L/D comparison within the LAUGH-Claw workflow. In contrast, 2VSM was selected as a newly introduced viral protein benchmark to evaluate whether the same stereochemistry-aware pseudo-mirror strategy could produce plausible D-peptide hypotheses beyond the lead-peptide-referenced cases. The aim was to test workflow generality, not to claim immediate therapeutic relevance. Structure files were taken from graphmake/correct_structures after contaminated files from earlier exports had been removed. For each target, receptor and peptide chains were checked for sequence consistency, and local pockets were defined from peptide-proximal residues. The figure-generation and PyMOL rendering scripts distributed with the project files retain the chain assignments, curated PDB/CIF sources, and pocket-selection expressions.[29,34,38]

### 2.3. L-Peptide Library Generation via BoltzGen

L-peptide precursor information was generated with the project-local BoltzGen installation and treated as the L-compatible design stage; no D-peptide-specific retraining was used. During candidate generation, target structures and peptide-accessible interface regions were kept fixed. The analyses in this manuscript use the archived BoltzGen-derived candidate tables included with the project files, while command-level reruns are documented in the public repository. When scripts expose stochastic controls, the corresponding seed or command argument is recorded in the workflow examples rather than reconstructed afterward.

Candidate accounting was performed separately for the three target workflows. For NDUFA9 and NOTCH1, the first 500 records retained from 5,000 ranked parents by parent-level head(500) were decomposed using a one-residue sliding stride and 5-residue windows. For NDUFA9, each retained parent record yielded 373 five-residue windows, producing 186,500 window instances in total; for NOTCH1, each retained parent record yielded 175 five-residue windows, producing 87,500 window instances.

Affinity scoring was performed on a second-stage 500-row subset of the expanded NDUFA9 and NOTCH1 window pools. In the archived batch scripts, the expanded tables were sorted by Parent_Binding_Rate in descending order and the first 500 rows were submitted as YAML jobs. For NDUFA9, Parent_Binding_Rate was uniform in the relevant expanded pool, so the stable sort did not alter row order and the submitted subset corresponded to the first 500 expanded rows. For NOTCH1, the same field was used to rank the expanded pool before selecting the first 500 rows. No additional sequence-deduplication, physicochemical-property threshold, or IC50 threshold was applied before these affinity-scoring jobs.

For 2VSM Track A, the 3,495 five-residue window instances were deduplicated to 2,033 unique 5-mers, all of which were scored in the separate exploratory branch. This branch did not contribute to the final 1,007-record affinity library. Track B instead consisted of 500 direct mixed 8/9-residue candidate rows submitted for affinity scoring and supplied the final 2VSM library.

For sequence-level affinity analysis, retained YAML job inputs were paired with the corresponding same-index raw Boltz2 affinity outputs before aggregation. Repeated instances of the same D-peptide sequence were then collapsed at the sequence level by retaining the minimum predicted nominal IC50 for that sequence. This sequence-level accounting is used throughout the affinity-landscape and ranking analyses.

For NDUFA9 and NOTCH1, the retained target-specific pipelines used fixed five-residue sliding windows with a one-residue stride. The retained records do not document a systematic alternative-length sweep for these two targets.

For 2VSM, two different candidate representations were retained. Track A used the same five-residue sliding-window procedure and generated 3,495 window instances corresponding to 2,033 unique 5-mers; this exploratory branch was scored separately and did not contribute to the final affinity library. Track B, which supplied the final 2VSM affinity-analysis library, did not use sliding windows. Instead, 500 full candidate sequences were submitted directly and comprised mixed eight- and nine-residue peptides.

Accordingly, the final target-specific libraries do not represent a controlled optimization of one common peptide length. The retained lengths reflect the candidate-generation branches present in the archived workflows rather than a systematic multi-length optimization experiment.

### 2.4. RDKit-Enabled Stereochemical Inversion and Physicochemical Profiling

RDKit-based molecular construction was used for stereochemical inversion and for calculating physicochemical descriptors such as LogP, TPSA, and molecular weight (RDKit version 2022.09.5). Candidate windows extracted from L-peptides were converted into molecular representations before inversion. All defined tetrahedral chiral tags in the RDKit molecular graph were inverted atom by atom (CHI_TETRAHEDRAL_CW ↔ CHI_TETRAHEDRAL_CCW), rather than by applying a residue-level assumption about absolute R/S configuration. RDKit stereochemistry was then reassigned and canonical isomeric SMILES were regenerated. This atom-level procedure also inverts additional side-chain stereocenters in residues such as isoleucine, whereas atoms without a defined tetrahedral stereocenter remain unchanged. The resulting D-peptide SMILES strings retained explicit stereochemical tags and were used as unambiguous topological inputs for the affinity-oriented scoring step.

To verify stereochemical representation independently of the production conversion step, representative rank-1 candidates were reconstructed in their L-form directly from the amino-acid sequence using RDKit MolFromSequence. Molecular connectivity was compared after removal of stereochemical annotations, and an independent full-mirror reference was generated by reversing every defined tetrahedral chiral tag. Canonical isomeric SMILES and atom-level CIP assignments were then compared with the D-peptide SMILES that had actually been used as Boltz2 scoring inputs. For NDUFA9 d-VIIPY, all 7 defined stereocenters were inverted while molecular connectivity remained unchanged; importantly, both the Cα and Cβ stereocenters of each isoleucine residue were inverted. The same validation passed for NOTCH1 d-MIFPY (6/6 defined stereocenters) and 2VSM d-PLPPIKPR (9/9 defined stereocenters). In all three cases, the stored D-peptide canonical isomeric SMILES exactly matched the independently generated full-mirror reference.

### Representative stereochemical validation example

For VIIPY, the canonical isomeric L-peptide SMILES was:

CC[C@H](C)[C@H](NC(=O)[C@@H](N)C(C)C)C(=O)N[C@H]

(C(=O)N1CCC[C@H]1C(=O)N[C@@H](Cc1ccc(O)cc1)C(=O)O)[C@@H](C)CC

The corresponding stored D-peptide SMILES was:

CC[C@@H](C)[C@@H](NC(=O)[C@H](N)C(C)C)C(=O)N[C@@H]

(C(=O)N1CCC[C@@H]1C(=O)N[C@H](Cc1ccc(O)cc1)C(=O)O)[C@H](C)CC

See Table 5 for VIIPY atom-level validation and Table 6 for the three-target summary.

### 2.5. Boltz2 Affinity Ranking

Boltz2 affinity-oriented ranking was carried out with the affinity-specific checkpoint and is related to the broader Boltz family of biomolecular interaction modeling tools.[3,39] For final D-peptide candidate scoring, each YAML input specified the receptor as a protein entry and the D-peptide candidate as a stereochemically explicit SMILES ligand. Therefore, the final scoring input followed a receptor-plus-ligand layout rather than treating the D-peptide only as sequence metadata. Environment details, model-cache sources, and reusable command templates are recorded in the public repository, including examples/template_affinity.yaml, examples/boltz2_predict.py, examples/run_pipeline.py, and references/boltz2-scoring.md. A representative command template was boltz predict candidate_00000.yaml --model boltz2 --diffusion_samples 1 --sampling_steps 200 --out_dir <OUTPUT_DIR>, with the affinity-specific checkpoint enabled by the project template. GPU acceleration and explicit output directories were used together. These values are computational estimates and should not be interpreted as experimental affinity measurements.

Boltz2 continuous affinity predictions were read from the affinity_pred_value field. According to the Boltz2 output definition, this value represents log10(IC50), with IC50 expressed in μM. Predicted nominal IC50 values were therefore reported in nM according to

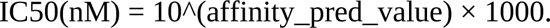

The separate affinity_probability_binary field represents binder-versus-decoy probability and was not used as the continuous affinity value for sequence-level ranking. Because these values are computational model outputs rather than experimental measurements, we refer to the converted values as predicted nominal IC50 estimates and use them primarily for relative candidate prioritization.

The ΔG values reported in the previous version were deterministically derived from the same predicted nominal IC50 values and therefore did not constitute independent binding-free-energy predictions. Because this transformation added no independent information and required an implicit equivalence between IC50 and an equilibrium binding constant, the derived ΔG metric was removed from the analysis.

### 2.6. Retrospective peptide-binding benchmark for affinity-score interpretation

To examine how Boltz2-derived nominal IC50 values should be interpreted in peptide-ranking applications, we performed a retrospective benchmark using experimentally characterized protein–peptide complexes from the PEPBI dataset.[48]

We restricted the benchmark to peptides 5–9 residues in length with valid experimental Kd values and canonical amino-acid sequences. After removal of crystallographic duplicate representations, 18 experimental records remained. Consolidation of repeated experimental measurements for identical protein–peptide inputs yielded a frozen benchmark of 15 unique protein–peptide inputs spanning seven binding groups. Repeated experimental Kd measurements for an identical protein–peptide input were summarized by the geometric mean, equivalent to averaging in log10(Kd) space.

Because the experimental measurements were obtained for natural L-peptides, the benchmark used the corresponding L-peptide representations rather than stereochemically inverted D-peptides. Each peptide was represented as an explicit canonical isomeric SMILES ligand and evaluated using the same Boltz2 affinity workflow and inference settings used for manuscript candidate ranking.

The benchmark and analysis plan were frozen before Boltz2 prediction, and no samples were excluded after prediction.

Experimental Kd and Boltz2-derived nominal IC50 were not treated as identical physical quantities. The primary analysis therefore assessed within-binding-group pairwise ordering: for peptide pairs evaluated against the same protein context, lower experimental Kd and lower predicted nominal IC50 were each interpreted as the stronger-ranked member of the pair. Five binding groups contained at least two distinct peptide inputs, yielding 12 preregistered pairwise comparisons.

Across all unique inputs, Spearman and Pearson correlations between log10 experimental Kd and the Boltz2 continuous affinity output (affinity_pred_value) were calculated as secondary descriptive analyses. The complete benchmark results are provided in Supplementary Table S2.

### 2.7. Statistical Analysis

All computational outputs were summarized using descriptive statistics, mean ± standard deviation, Pearson correlation coefficients, or 95% bootstrap confidence intervals, as appropriate. The historical analysis record specified 5,000 bootstrap resamples with a fixed random seed. However, the original resampling implementation and exact seed value could not be independently reconstructed from the retained project artifacts. The resulting intervals are therefore retained as descriptive uncertainty summaries rather than independently reproduced inferential estimates. For the ablation analysis, a run was counted as successful only when the exported success flag was true and a finite iPTM value was available. The success rate was calculated as the number of successfully scored runs divided by the 200 attempted runs for each target-configuration pair. For the retrospective peptide-binding benchmark, two-sided P values for the secondary Spearman and Pearson correlations are reported descriptively; within-binding-group ordering agreement remains the primary endpoint.

The retained ablation artifacts preserve configuration-level success counts but generally do not preserve run-specific root causes for unsuccessful attempts. Accordingly, configuration differences in success rate are reported descriptively, with 95% Wilson intervals, but are not attributed to a specific molecular or computational failure mechanism. Repeated inputs occur in some retained ablation runs. The Wilson intervals do not resolve this dependence and are not interpreted as uncertainty estimates for independent trials.

For two recovered 2VSM control exports (random chirality and random amino acid), the currently retained IC50-endpoint export counts do not match the frozen iPTM-based success counts used in the reported ablation analysis. Because the endpoints are not equivalent, the frozen counts were retained and the later exports were not used to reinterpret historical failure causes.

Because the NDUFA9 and NOTCH1 landscape libraries were derived from stride-1 five-residue windows, adjacent candidates share four residues and therefore should not be treated as independent observations for formal inferential statistics. Accordingly, descriptor-affinity correlations and amino-acid enrichment analyses are interpreted descriptively rather than as independent-sample significance tests.

To assess whether the observed descriptor-affinity trends were driven solely by direct overlap between adjacent windows, we performed a fixed non-overlap sensitivity analysis. NDUFA9 and NOTCH1 sequence-level candidates were partitioned into five prespecified subsets according to Window_Index modulo 5. Within each subset, successive retained windows do not directly overlap in residue coordinates. Pearson correlations between MW, LogP, TPSA and log10(predicted nominal IC50) were recomputed within each phase, and the median and range across all five phases were summarized. No phase was selected according to the observed correlation result. This analysis reduces direct adjacent-window overlap but is not presented as establishing complete statistical independence. The phase summaries are descriptive sensitivity results for the retained candidate libraries and are not independent replications or tests of biological significance.

The final QC-valid 2VSM Track B analysis set contained 349 full-length eight-residue candidates derived from directly submitted sequences rather than stride-1 windows and was therefore not subjected to the phase analysis.

The amino-acid enrichment analysis is descriptive. It compares the top-20 candidate composition with the corresponding target-library background and is displayed as log2 enrichment. No inferential P value or confidence interval is assigned to this analysis, and overlapping-window candidates are not interpreted as independent biological replicates.

The bootstrap intervals shown for the ablation analysis were generated from the separate ablation-run analysis rather than from the Figure 4 stride-1 sequence-level landscape, so the direct adjacent-window dependence described above does not apply in the same form. However, the retained project artifacts do not permit independent reconstruction of the original bootstrap resampling implementation, and repeated inputs occur among some retained ablation runs. We therefore interpret these bootstrap intervals as descriptive uncertainty summaries and do not use them for formal significance claims.

### Retrospective provenance audit of workflow auditability

Because the original workflow was not prospectively instrumented as an auditability benchmark, auditability was assessed retrospectively from retained project artifacts rather than as a prospective performance test. A retained incident was defined as a source-linked workflow record containing an abnormal status, corrective decision, recovery action, or explicit operator intervention. For each retained incident, six provenance fields were assessed: (1) target/stage identity, (2) input artifact or representation, (3) command/instruction or action, (4) status/error, (5) output artifact, and (6) timestamp or ordered execution context. Provenance completeness was calculated as the fraction of these six fields present for each retained incident.

Recovery metrics were computed only within nested, evidence-supported subsets: detected abnormal condition → documented recovery action → verified recovery execution → verified successful outcome. Human intervention was counted only when an explicit retained operator/user instruction changed, approved, retried, reformulated, or redirected execution. These quantities describe incidence and record completeness among retained audited incidents and should not be interpreted as global workflow failure-detection, autonomy, or intervention rates.

### 2.8. Computational environment and performance characterization

In this study, ‘high-throughput’ denotes automated batch processing of hundreds to thousands of computational hypotheses. The term does not claim superior computational efficiency, reduced cost, or greater reliability relative to an alternative workflow.

To provide quantitative context for the term high-throughput, we examined both retained historical runtime records and a controlled revision-era benchmark. A retained historical log documented completion of the 2VSM BoltzGen design, inverse-folding, and folding stages for 5,000 candidates in 57.32 h on one computational device, corresponding to 87.22 candidates h−1. The exact historical GPU model was not preserved.

A separate retained partial historical 2VSM Track B log documented 387 completed Boltz2 affinity jobs over 19.282 h, corresponding to 20.07 completed jobs h−1, with a median runtime of 179.4 s per completed job. Because this historical run was incomplete and its GPU model was not retained, it is reported as a provenance-backed historical performance observation rather than as an end-to-end benchmark.

To provide hardware-specific timing under documented conditions, we additionally performed a controlled revision-era Boltz2 benchmark on one NVIDIA GeForce RTX 4090 GPU (24,564 MiB VRAM), with an AMD EPYC 7402 24-Core CPU, 52 GiB system RAM, CUDA 13.2, and NVIDIA driver 595.58.03. After two untimed warm-up jobs, 30 prespecified frozen 2VSM Track B jobs were executed sequentially using --model boltz2, --diffusion_samples 1, and --sampling_steps 200. All 30 completed successfully in 2733.4 s (0.759 h), corresponding to 39.51 jobs h−1. The median runtime was 91.11 s per job (IQR 90.01–92.00 s), and peak sampled GPU memory was 8,096 MiB. Model weights were already cached; MSA data were obtained through the configured server, although remote MSA cache state could not be independently verified.

Deterministic preprocessing was comparatively small in this controlled environment: sorting, D-SMILES conversion, and YAML serialization for 500 Track B rows required a median of 0.419 s across three runs, while parsing and aggregating 387 archived affinity JSON files required a median of 0.009 s. A controlled revision-era BoltzGen timing rerun was not used because the original launch command and stochastic seed were not retained, preventing a scientifically equivalent benchmark. These measurements characterize computational batch processing and should not be interpreted as evidence of speed or cost superiority over manual or alternative workflow systems.

### 2.9. Data and Code Availability

Reusable workflow examples, YAML templates, command-line instructions, and conversion tests are available at https://github.com/mingjianzhang20-glitch/Laugh-Claw (code snapshot 5ae8e49). These examples include examples/run_pipeline.py, examples/boltz2_predict.py, examples/smiles_builder.py, and examples/template_affinity.yaml; they illustrate workflow use and are distinct from the historical reconstruction of the manuscript results. The sequence-level results and retained reconstruction records are supplied separately in Supplementary Data 1 (Supplementary_Data_1_sequence_results.zip). This archive contains the 1,007 pre-QC sequence-level records, the 897 QC-valid records, three job-to-sequence mapping tables, the corresponding retained YAML inputs and raw affinity JSON outputs, original candidate spreadsheets, and a per-sequence provenance and QC audit. Its README and manifest identify the files, their roles, and SHA-256 checksums. The complete original reconstruction script was not recovered. The accompanying verify_records.py is a new model-independent audit utility for the frozen records, not the original reconstruction program.

## RESULTS

### 3.1. LAUGH-Claw Enables Scalable Stereochemistry-Aware D-Peptide Library

The LAUGH-Claw workflow links L-trained peptide design tools with explicit D-peptide ligand scoring (Figure 1). In this framework, the LLM-agent coordinates executable modules rather than acting as a standalone molecular predictor. BoltzGen generates L-peptide precursor information around the target interface, sliding-window extraction decomposes candidate regions, RDKit performs stereochemical inversion, and stereochemically explicit D-peptide SMILES are passed to Boltz2 for affinity-oriented ranking. The agentic layer adds value by tracking the state of each candidate through representation changes, enforcing valid D-SMILES construction, separating raw enumeration from QC-retained analysis records, and exporting reproducible tables and figures.

Candidate counts were tracked at three distinct levels: pre-scoring window or candidate instances, affinity-scoring jobs, and unique sequence-level library records. For NDUFA9, the 500 retained parent records each yielded 373 five-residue windows, producing 186,500 window instances (500 × 373). A 500-row scoring subset, selected by the archived batch-script rule described in Methods, was submitted to Boltz2, 498 jobs returned valid raw affinity outputs, and sequence-level aggregation yielded 373 unique NDUFA9 records. For NOTCH1, the 500 retained parent records each yielded 175 five-residue windows, producing 87,500 window instances (500 × 175). Of 500 submitted affinity jobs, 499 returned valid raw affinity outputs, and sequence-level aggregation yielded 175 unique NOTCH1 records.

The 2VSM workflow contained two distinct branches. The previously reported 3,495 windows belong to an exploratory 5-mer branch (Track A), which contained 2,033 unique 5-mers and did not enter the final affinity library. The final 2VSM library instead derives from Track B, a parallel set of 500 direct mixed 8- and 9-residue affinity inputs. These represented 459 unique sequence-level records. Of these, 349 had at least one valid affinity output, whereas 110 had no valid affinity value. Consequently, the final raw sequence-level library contains 1,007 records in total (373 NDUFA9 + 175 NOTCH1 + 459 2VSM), of which 897 were retained for affinity-landscape analysis (373 + 175 + 349).

To ensure sequence-to-score integrity, the sequence-level libraries were reconstructed directly from the retained YAML job inputs and corresponding same-index raw Boltz2 affinity outputs before sequence-level aggregation and ranking. Reconciliation of counting units distinguishes window instances, submitted jobs, unique sequences, and the two 2VSM branches; correcting sequence-to-score assignments instead concerns pairing each sequence input with its corresponding affinity output. All affinity-threshold counts refer to deduplicated sequence-level records. At the predefined nominal 1 μM computational prioritization threshold, 235 NDUFA9 sequences, 3 NOTCH1 sequences, and 58 2VSM sequences met the criterion, for a total of 296 sequence-level candidates. The earlier NDUFA9 counts of 303 and 264 are superseded by 235 unique QC-valid sequences below this threshold. The derivations of those earlier counts could not be reconstructed from retained records.

The rank-1 candidates were d-VIIPY for NDUFA9, d-MIFPY for NOTCH1, and d-PLPPIKPR for 2VSM, with predicted nominal IC50 values of 45.2, 574.2, and 44.8 nM, respectively. These ranked records are intended as reproducible prioritization layers rather than evidence of experimentally measured potency. Here, the prefix d- denotes an all-D-peptide representation generated through stereochemical inversion; it does not indicate an experimentally verified binding class.

The candidate-flow summary for the affinity-analysis dataset is provided in Table 4.

Computational performance measurements provide scale context for the automated workflow. The retained historical 2VSM BoltzGen run processed 5,000 candidates through design, inverse-folding, and folding stages in 57.32 h (87.22 candidates h−1). A partial historical Boltz2 affinity run completed 387 jobs in 19.282 h (20.07 completed jobs h−1; median 179.4 s/job). Because the historical GPU model was not retained, these observations are separated from the hardware-specific revision benchmark. On a single RTX 4090, the controlled 30-job Boltz2 benchmark completed all jobs in 0.759 h, corresponding to 39.51 jobs h−1 with a median runtime of 91.11 s/job.

### 3.2. Target-Dependent Predicted Affinity Landscapes

Predicted nominal IC50 landscapes were calculated from the final sequence-level libraries (Figure 3a–c). The analysis set contained 897 QC-valid candidates from 1,007 raw sequence-level records; the 110 excluded records were 2VSM sequences for which no valid affinity output was available. For NDUFA9, predicted nominal IC50 values ranged from 45.2 to 7,678.1 nM, with a median of 761.5 nM and an IQR of 459.8–1,363.0 nM (n = 373). A total of 235 of 373 NDUFA9 candidates, or 63.0%, fell below the nominal 1 μM model-output threshold. NOTCH1 ranged from 574.2 to 24,614.1 nM, with a median of 6,139.3 nM and an IQR of 3,680.8–9,732.4 nM (n = 175); 3 of 175 candidates, or 1.7%, were below the nominal 1 μM model-output threshold. For 2VSM, predicted nominal IC50 values ranged from 44.8 to 95,730.9 nM, with a median of 5,266.9 nM and an IQR of 1,657.0–12,460.7 nM (n = 349), and 58 of 349 candidates, or 16.6%, were below the nominal 1 μM model-output threshold. Additional summaries of the Top-10 candidates are provided in Supplementary Figures S1 and S2; Supplementary Figure S5 shows empirical cumulative distributions for the full QC-valid D-peptide libraries.

**Figure 3.**
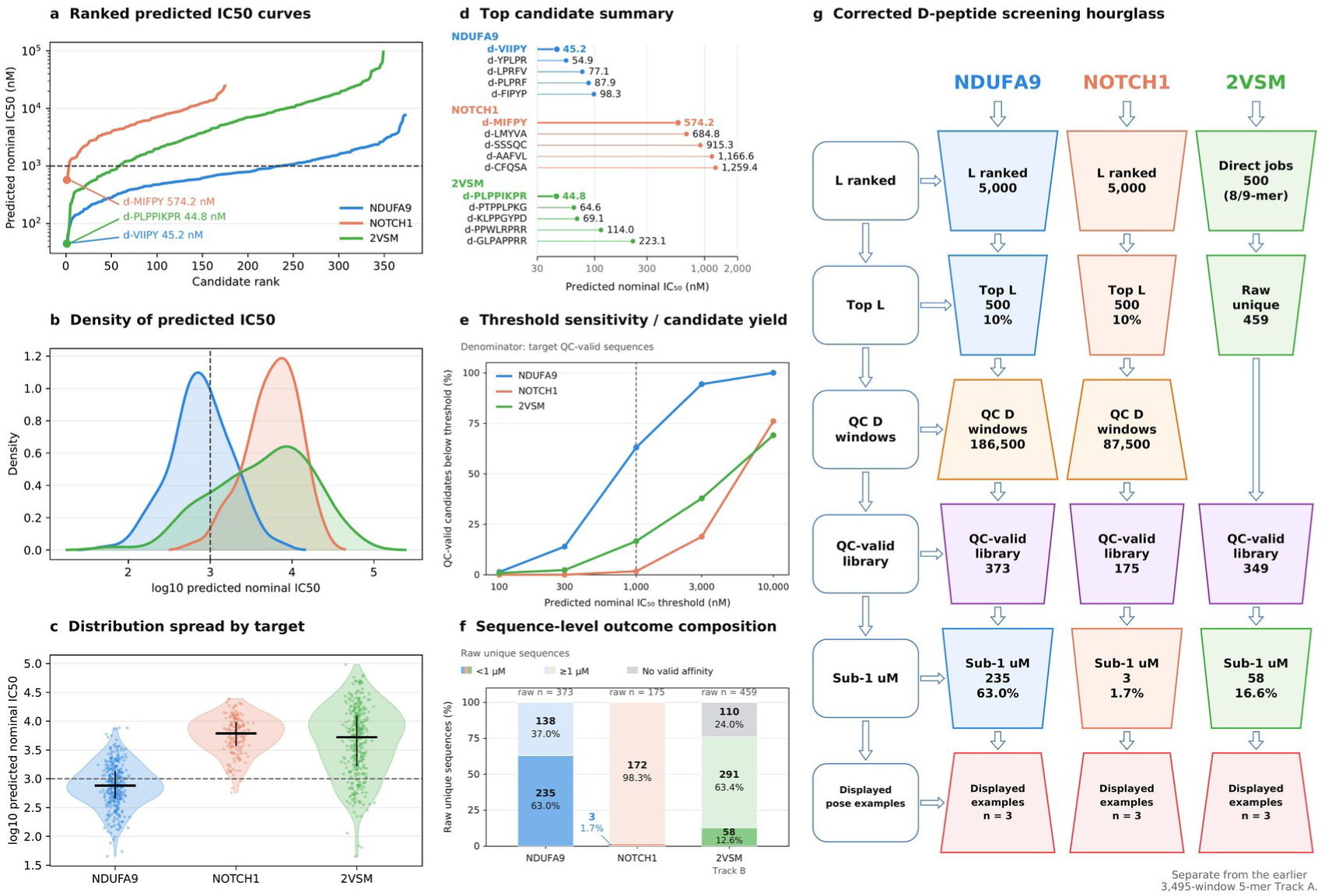
Predicted-affinity landscape, candidate prioritization, and workflow accounting across the three targets. (a) Ranked predicted nominal IC50 curves for NDUFA9, NOTCH1, and 2VSM, with the top-ranked D-peptide candidates highlighted. (b) Kernel-density estimates of log10(predicted nominal IC50) showing target-dependent affinity distributions. (c) Target-wise distribution spread of log10(predicted nominal IC50). (d) Top-five D-peptide candidates for each target, displayed according to predicted nominal IC50. (e) Threshold-sensitivity analysis showing the fraction of QC-valid candidates below predicted nominal IC50 thresholds of 100, 300, 1,000, 3,000, and 10,000 nM. (f) Sequence-level outcome composition showing candidates below 1 μM, candidates at or above 1 μM, and sequences without a valid affinity estimate. (g) D-peptide screening hourglass summarizing parent ranking, window generation or direct-job generation, sequence-level QC, sub-1 μM prioritization, and the displayed pose-example stage. For 2VSM, the earlier 3,495-window 5-mer Track A was an exploratory branch and was not included in the final Track B library derived from mixed 8/9-mer inputs. The final n=3 per target denotes the illustrative predicted pose examples displayed in Figure 6 and should not be interpreted as a reconstructed quantitative pose-QC pass count.

The top-five candidate summary and threshold-sensitivity analysis further show that the target-dependent prioritization pattern is not restricted to a single nominal 1 μM model-output cutoff (Figure 3d,e). Sequence-level accounting distinguishes QC-valid candidates from sequences lacking valid affinity estimates, particularly for the 2VSM Track B library (Figure 3f), while the screening hourglass summarizes the distinct workflow stages and separates the exploratory 2VSM 5-mer Track A from the final Track B library derived from mixed 8/9-mer inputs (Figure 3g).

These distributional differences primarily describe target-dependent behavior of the model-derived scoring landscapes and should not be interpreted as direct evidence of the underlying structural mechanism. One possible interpretation is that the lower predicted nominal IC50 distribution observed for NDUFA9 may be compatible with the representation of its groove-like interface by short peptide windows, whereas the higher predicted nominal IC50 distribution observed for NOTCH1 may reflect limitations of representing its extended polar interface with the same short-window strategy. Likewise, the broad 2VSM distribution could be influenced by local structural and conformational features of the viral PPI pocket. These explanations are hypothesis-generating interpretations of the computational outputs rather than experimentally established mechanisms.

A retrospective peptide-binding benchmark was used to examine the appropriate interpretation of Boltz2-derived nominal IC50 values. The frozen benchmark contained 15 unique protein–peptide inputs across seven binding groups, including 12 preregistered within-group peptide-pair comparisons. Boltz2 successfully evaluated all 15 inputs and reproduced the experimental Kd ordering in 10/12 within-group comparisons (83.3%). These 12 within-group pairwise comparisons reuse peptide inputs within binding groups and therefore do not constitute 12 independent validation cases. However, across all 15 heterogeneous protein–peptide inputs, the continuous Boltz2 affinity output showed essentially no global association with experimental Kd (Spearman ρ = 0.007, P = 0.980; Pearson r = -0.084, P = 0.765). These results provide limited retrospective support for using the Boltz2 affinity output for relative peptide prioritization within a fixed target context, but they do not support interpretation of the nominal IC50 values as quantitatively calibrated experimental potency estimates. The benchmark used natural L-peptides and provides no direct experimental validation of the proposed D-peptides. Accordingly, predicted values such as 44.8 or 45.2 nM are interpreted here as model-derived target-specific ranking quantities rather than evidence of experimentally established nanomolar binding. Complete benchmark results are provided in Supplementary Table S2.

### 3.3. Prioritized D-Peptides Show Interface-Specific Sequence and Physicochemical Signatures

Cross-target physicochemical differences should be interpreted with caution because peptide length was not controlled across the final libraries. NDUFA9 and NOTCH1 were represented by five-residue windows, whereas the final QC-valid 2VSM analysis set contained 349 full-length eight-residue candidates. Consequently, part of the between-target variation in molecular weight, TPSA, and sequence-level properties may reflect peptide length rather than target-specific interaction chemistry alone. These comparisons are therefore descriptive rather than length-controlled.

Sequence and physicochemical analyses describe the prioritized candidate subsets (Figure 4). Panels a–c show position-specific residue frequencies within each target’s top-20 candidates, whereas panel d shows log2 enrichment relative to the corresponding target-library background. For NDUFA9, Arg, Leu, and Ile showed positive log2 enrichment, whereas Gly and Val showed negative log2 enrichment. The NOTCH1 top-20 frequency display included Leu, Ser, Gln, Ala, and Gly (Figure 4b). The 2VSM top-20 frequency display featured Pro at multiple positions and Gly at selected positions (Figure 4c). The occurrence or frequency of a residue within a selected subset does not by itself establish enrichment relative to the corresponding library background. These sequence-level patterns are descriptive and do not establish a molecular recognition mechanism. Physicochemical descriptors also showed target-specific behavior (Figure 4). Position-wise hydrophobicity patterns differed across the three systems, while global coupling between bulk descriptors and predicted affinity remained weak. No inferential P value or confidence interval is assigned to this analysis, and overlapping-window candidates are not interpreted as independent biological replicates. The observed descriptor-affinity correlations differed across the target-specific candidate libraries and are reported descriptively. For NDUFA9 (n = 373), Pearson correlations with log10(predicted nominal IC50) were r = -0.573 for MW, r = -0.507 for LogP, and r = -0.055 for TPSA. For NOTCH1 (n = 175), the corresponding values were r = 0.128, -0.150, and 0.275. For 2VSM (n = 349), the corresponding values were r = -0.678, 0.069, and -0.339.

**Figure 4.**
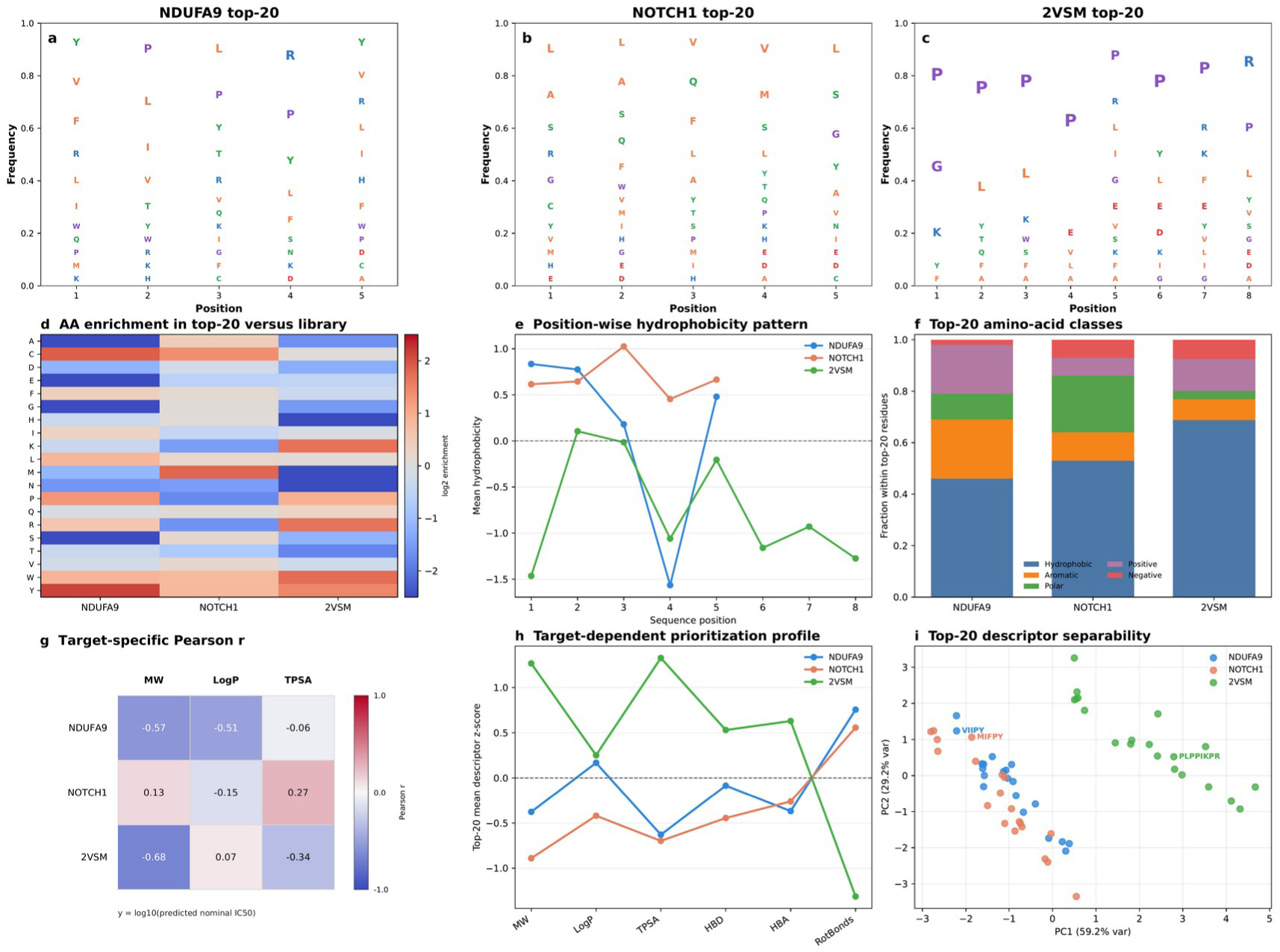
Sequence and physicochemical signatures of prioritized D-peptide candidates. (a) NDUFA9 top-20 sequence logo. (b) NOTCH1 top-20 sequence logo. (c) 2VSM top-20 sequence logo. (d) Descriptive amino-acid log2 enrichment compares the top-20 candidates with the corresponding target-library background; no inferential significance test is assigned. (e) Position-wise hydrophobicity patterns show mean hydrophobicity trends across peptide positions. (f) Amino-acid class summaries group residues into hydrophobic, aromatic, polar, positive, and negative classes. (g) Descriptive Pearson correlations summarize MW, LogP, and TPSA associations with log10(predicted nominal IC50) for each target. (h) Target-dependent prioritization profiles compare the mean standardized MW, LogP, TPSA, HBD, HBA, and RotBonds values of the Top-20 candidates for each target, using the pooled 60-candidate Top-20 set as the standardization reference. (i) Principal-component analysis of the same standardized six-descriptor data projects the Top-20 candidates into two dimensions; PC1 and PC2 explain 59.2% and 29.2% of the variance, respectively, with the rank-1 candidate for each target labeled. MW denotes molecular weight, LogP denotes a hydrophobicity proxy, and TPSA denotes topological polar surface area. These analyses are interpretability layers and do not establish binding.

When all 897 records were pooled, the corresponding correlations were substantially weaker or changed in magnitude (MW r = 0.046, LogP r = 0.148, TPSA r = 0.288), illustrating that pooled cross-target correlations are not an adequate substitute for target-specific analysis.

For NDUFA9 and NOTCH1, the five-phase non-overlapping-window sensitivity analysis broadly preserved the negative MW and LogP trends for NDUFA9, whereas the NOTCH1 correlations were weaker and more variable across phases. The full phase-wise summary is provided in Supplementary Table S3. These phase summaries reduce direct adjacent-window overlap but do not establish complete independence, inferential significance, or biological validation.

These descriptive sequence-level patterns may motivate hypotheses for target-specific experimental follow-up, but do not establish interface complementarity. Additional sequence-composition and descriptor-level supporting analyses are shown in Supplementary Figures S6–S9.

### 3.4. Ablation Analysis Reveals Target-Dependent Score Calibration

The pseudo-mirror condition did not show a consistent iPTM advantage over the L-direct condition. Mean iPTM values were 0.420 versus 0.443 for NDUFA9, 0.858 versus 0.853 for NOTCH1, and 0.666 versus 0.667 for 2VSM, respectively. The corresponding successful-run rates were 40.0% versus 41.0%, 36.0% versus 42.0%, and 43.5% versus 46.5%. Thus, the present ablation does not provide evidence that pseudo-mirror scoring is structurally superior to L-direct scoring.

For 2VSM, random-chirality and random-amino-acid controls produced higher mean iPTM values (0.789 and 0.767) than the pseudo-mirror condition (0.666), while their successful-run rates were lower (34.5% and 23.5% versus 43.5%). This discordance indicates that iPTM alone does not reliably distinguish candidate-generation conditions for this target. High structural interaction confidence can coexist with lower run success and does not establish stronger affinity-oriented prioritization.

Next, we compared four ablation settings: pseudo-mirror, L-direct, random chirality, and random amino-acid baseline (Figure 5 and Table 2). iPTM is interpreted as a structural interaction-confidence metric rather than direct affinity, and the success rate records the percentage of attempted runs that produced a successful scored output. Ablation results were target-dependent. For NDUFA9 and NOTCH1, random amino-acid controls substantially reduced iPTM relative to the pseudo-mirror setting, indicating that the model-derived structural-confidence score was sensitive to sequence randomization in these systems. This observation does not by itself establish a biological recognition mechanism. In contrast, 2VSM retained high iPTM under random-chirality and random amino-acid settings. This does not indicate that randomized 2VSM sequences are stronger affinity candidates. Instead, it shows that iPTM can remain high for this viral PPI pocket even when sequence identity is disrupted. The success-rate analysis reinforces this cautious interpretation. A configuration with high iPTM but lower scoring success, or a configuration that forms confident interfaces without corresponding affinity discrimination, should not be treated as a superior selection strategy. Therefore, the 2VSM case acts as a calibration warning: geometric interface confidence and affinity-oriented prioritization are related, but not interchangeable. iPTM should be interpreted together with predicted nominal IC50 and predicted pose context.

**Figure 5.**
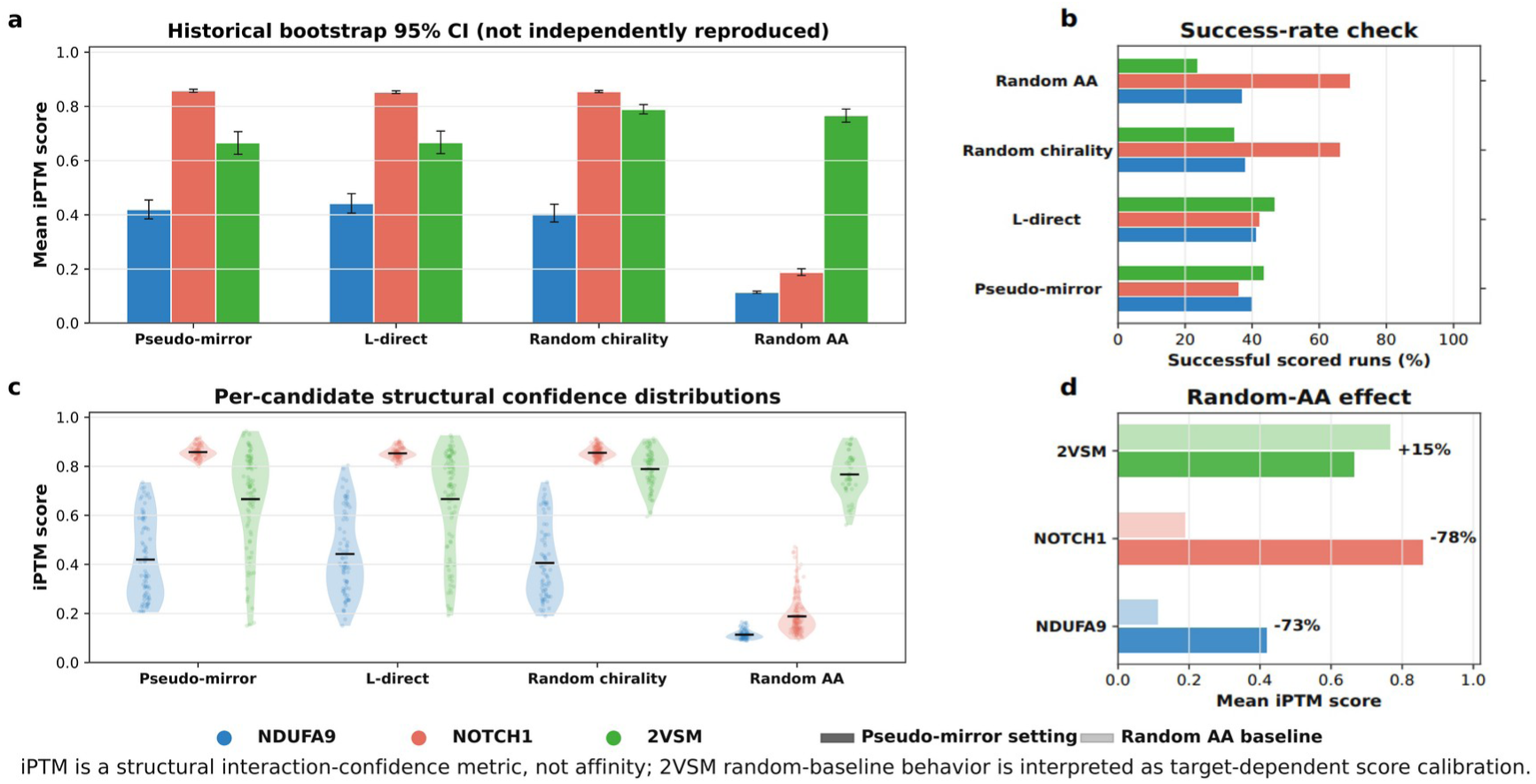
Workflow ablation and baseline comparison as target-dependent score calibration analysis. (a) Mean iPTM scores are compared across pseudo-mirror, L-direct, random-chirality, and random amino-acid configurations with historical bootstrap 95% confidence intervals that have not been independently reproduced. (b) Successful scored runs are reported as the percentage of attempted runs producing a valid success flag and finite iPTM value. (c) Per-candidate iPTM distributions show run-level structural interaction-confidence behavior; black markers indicate central tendency. (d) Random amino-acid baseline effects compare pseudo-mirror and random amino-acid settings by target. Each target-configuration setting used 200 attempted runs where available. The reported bootstrap intervals were historically generated using 5,000 resampling iterations with a fixed seed; the exact original resampling implementation and seed value could not be independently reconstructed from retained artifacts, so these intervals are interpreted descriptively. iPTM is a structural interaction-confidence metric, not an affinity measurement; 2VSM random-baseline behavior is interpreted as target-dependent score calibration rather than universal superiority or failure.

**Table 1.** Top five predicted D-peptide candidates per target from the final sequence-level libraries. The prefix d- denotes an all-D-peptide representation. Predicted nominal IC50 values are computational model estimates used for relative prioritization and should not be interpreted as experimentally measured affinities.

| **Target** | **Rank** | **D-peptide** | **Predicted nominal IC50 (nM)** |
|---|---|---|---|
| NDUFA9 | 1 | d-VIIPY | 45.2 |
| NDUFA9 | 2 | d-YPLPR | 54.9 |
| NDUFA9 | 3 | d-LPRFV | 77.1 |
| NDUFA9 | 4 | d-PLPRF | 87.9 |
| NDUFA9 | 5 | d-FIPYP | 98.3 |
| NOTCH1 | 1 | d-MIFPY | 574.2 |
| NOTCH1 | 2 | d-LMYVA | 684.8 |
| NOTCH1 | 3 | d-SSSQC | 915.3 |
| NOTCH1 | 4 | d-AAFVL | 1166.6 |
| NOTCH1 | 5 | d-CFQSA | 1259.4 |
| 2VSM | 1 | d-PLPPIKPR | 44.8 |
| 2VSM | 2 | d-PTPPLPKG | 64.6 |
| 2VSM | 3 | d-KLPPGYPD | 69.1 |
| 2VSM | 4 | d-PPWLRPRR | 114.0 |
| 2VSM | 5 | d-GLPAPPRR | 223.1 |

**Table 2.** Workflow component analysis supporting sequence-dependent candidate prioritization. Values report mean iPTM for successful scored runs, with successful/attempted counts in parentheses. iPTM is a structural interaction-confidence metric rather than an affinity value; high 2VSM baseline iPTM is interpreted as target-specific score calibration rather than binding evidence.

| **Config** | **Comparison setting** | **NDUFA9** | **NOTCH1** | **2VSM** | **Interpretation** |
|---|---|---|---|---|---|
| config1 | Pseudo-mirror workflow setting | 0.420 (80/200) | 0.858 (72/200) | 0.666 (87/200) | Reference structural-mode setting. |
| config2 | L-peptide direct setting | 0.443 (82/200) | 0.853 (84/200) | 0.667 (93/200) | Comparable to config1. |
| config3 | Random chirality setting | 0.406 (76/200) | 0.855 (132/200) | 0.789 (69/200) | 2VSM retained high iPTM. |
| config4 | Random amino-acid baseline | 0.114 (74/200) | 0.188 (138/200) | 0.767 (47/200) | Lower for NDUFA9 and NOTCH1; high 2VSM iPTM indicates calibration warning. |

The Wilson intervals summarize the 200-run success proportions descriptively; repeated inputs occur in some retained runs, and their dependence remains unresolved. These intervals are not used for independent-trial inference. The retained run artifacts also do not preserve sufficient diagnostic information to assign unsuccessful runs to specific causes. The observed rates therefore describe configuration-dependent differences in successful scored-run proportions, without establishing failure mechanisms.

Frozen success proportions and descriptive Wilson intervals are provided in Supplementary Table S6.

### 3.5. Prioritized Candidates Define Experimentally Testable D-Peptide Hypotheses

The final candidate set should be regarded as a set of experimentally testable D-peptide hypotheses generated by LAUGH-Claw. Following reconstruction of the final sequence-to-score mapping, the highest-ranked sequence-level candidates were d-VIIPY for NDUFA9, d-MIFPY for NOTCH1, and d-PLPPIKPR for 2VSM, with predicted nominal IC50 values of 45.2, 574.2, and 44.8 nM, respectively. These values are computational model estimates used for relative prioritization rather than experimentally measured affinities. The retrospective peptide-binding benchmark further indicates that these numerical values should be interpreted primarily in a target-specific ranking context rather than as calibrated experimental potency estimates.

For NDUFA9, d-VIIPY represents the highest-ranked candidate within a predicted landscape enriched below the nominal 1 μM model-output threshold. For NOTCH1, d-MIFPY is the highest-ranked sequence-level candidate, although its predicted nominal IC50 remains substantially higher than those of the top-ranked candidates for NDUFA9 and 2VSM. For 2VSM, d-PLPPIKPR is the highest-ranked candidate from the final QC-valid Track B library derived from mixed 8/9-mer inputs. These candidates provide target-specific hypotheses for experimental follow-up rather than evidence of confirmed binding.

The developability analysis places all three prioritized candidates in peptide-like chemical space beyond the conventional Rule-of-5 range (Table 3). This does not undermine their use as peptide ligand hypotheses, but it shifts the optimization focus toward stability, solubility, delivery, and experimental binding validation rather than conventional oral small-molecule criteria.

**Table 3.** Physicochemical properties of the rank-1 D-peptide candidates. Predicted nominal IC50 values are computational model estimates used for relative prioritization; MW, LogP, and TPSA were taken from the same descriptor CSV records used for Figure 4.

| **Target** | **Prioritized candidate** | **Predicted nominal IC50 (nM)** | **MW (Da)** | **LogP** | **TPSA (Å²)** |
|---|---|---|---|---|---|
| NDUFA9 | d-VIIPY | 45.2 | 603.8 | 1.54 | 191.2 |
| NOTCH1 | d-MIFPY | 574.2 | 669.9 | 1.83 | 191.2 |
| 2VSM | d-PLPPIKPR | 44.8 | 935.3 | -1.00 | 630.0 |

**Table 4.**
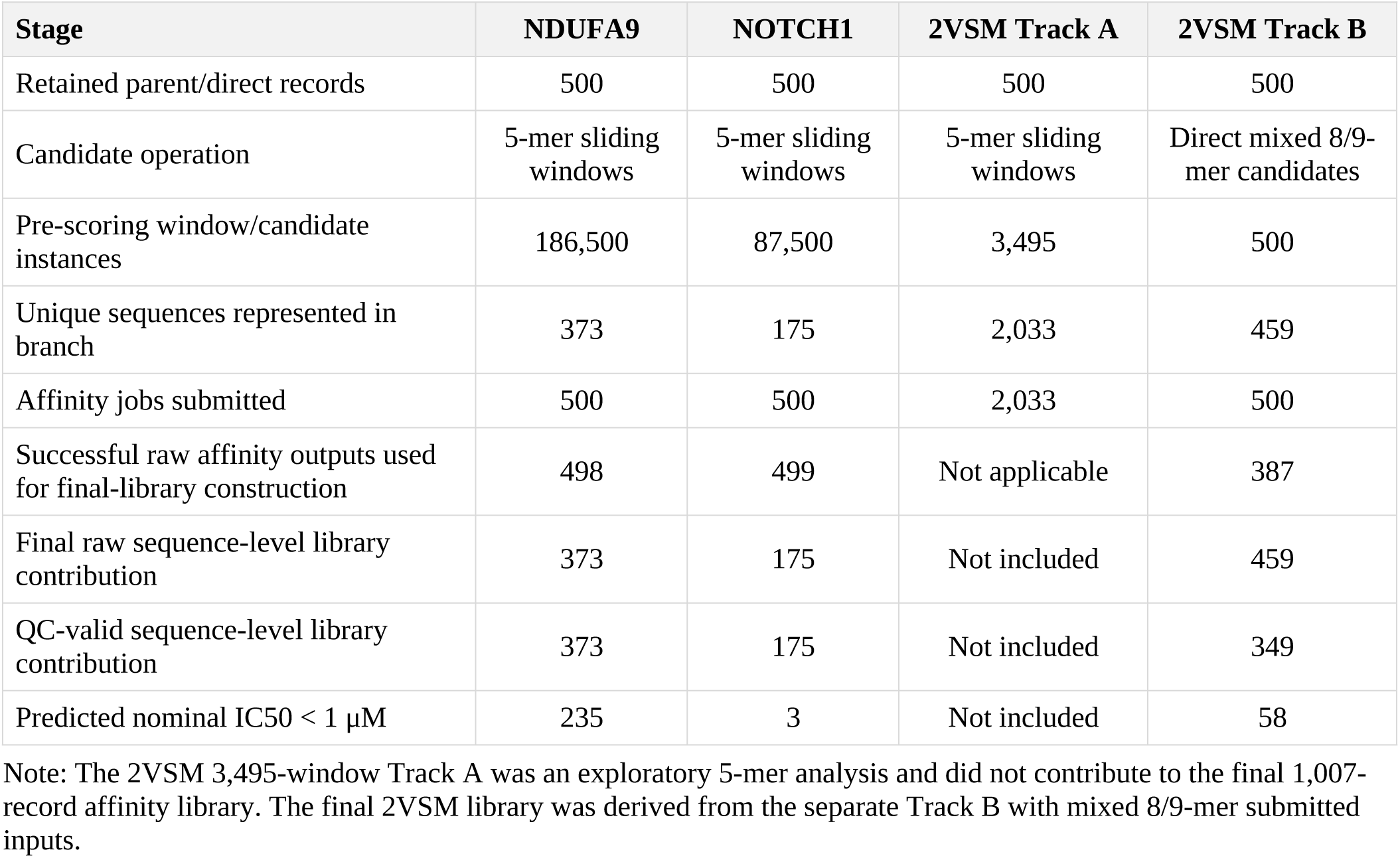
Candidate-flow summary for the affinity-analysis dataset.

**Table 5.** Representative atom-level stereochemical validation for VIIPY.

| **Residue** | **Stereocenter** | **L-form CIP** | **D-form CIP** | **Validation** |
|---|---|---|---|---|
| Val1 | Cα | S | R | Pass |
| Ile2 | Cα | S | R | Pass |
| Ile2 | Cβ | S | R | Pass |
| Ile3 | Cα | S | R | Pass |
| Ile3 | Cβ | S | R | Pass |
| Pro4 | Cα | S | R | Pass |
| Tyr5 | Cα | S | R | Pass |

Note: CIP assignments were determined after RDKit stereochemistry reassignment for the independently reconstructed L-form and the stored D-form used for Boltz2 scoring. Both the Cα and Cβ stereocenters of Ile2 and Ile3 were independently verified to invert from S in the L-form to R in the D-form, while molecular connectivity was preserved.

**Table 6.**
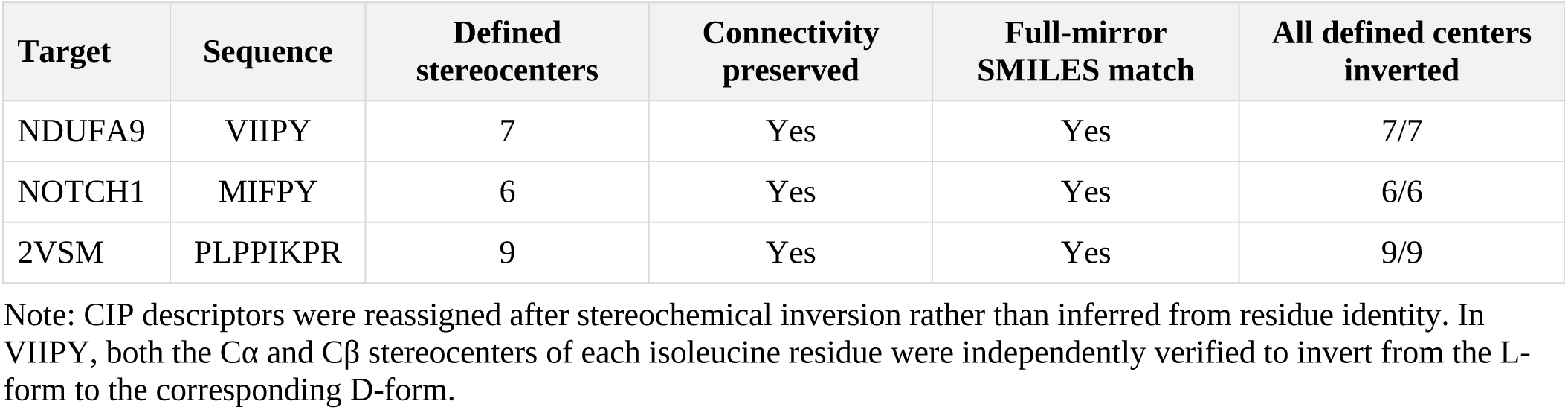
Stereochemical validation of representative D-peptide candidates.

### 3.6. Predicted Binding Pose Hypotheses Contextualize Experimental Follow-Up

Illustrative predicted same-pocket L/D pose overlays provide qualitative structural context for experimental planning (Figure 6). The retained revision artifacts verify the identities and predicted structures of the nine displayed examples, but do not preserve sufficient information to reconstruct the historical numerical pose-selection thresholds, candidate universe, or candidate-level pass/fail accounting. Accordingly, these overlays are presented as illustrative, hypothesis-generating predicted poses rather than as candidates demonstrated to pass a reproducible quantitative pose-QC protocol. The value of these pose models is to transform ranked sequences into testable structural questions. SPR, BLI, or MST experiments can determine whether predicted ranking corresponds to measurable binding,[40] competition assays can test whether binding occurs at the expected interface, and focused analog libraries can examine whether the highlighted residues and sequence motifs are required for activity. This staged validation path is more appropriate than treating predicted poses as direct evidence of binding. Additional target-pocket renderings and illustrative predicted same-pocket L/D pose overlays are provided in Supplementary Figures S13 and S14.

**Figure 6.**
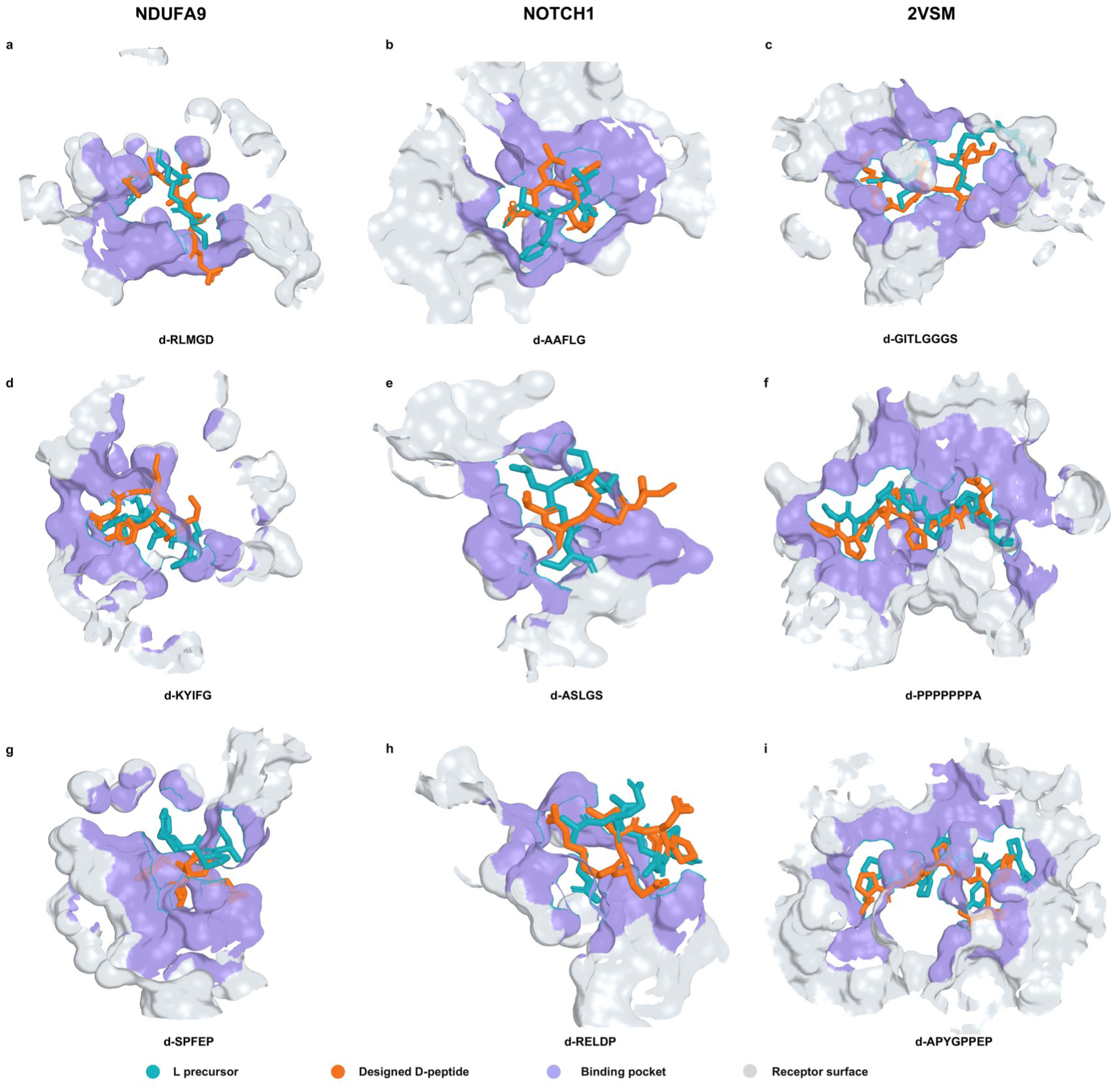
Illustrative predicted same-pocket L/D pose overlays for experimentally testable D-peptide hypotheses generated by LAUGH-Claw. (a) NDUFA9 d-RLMGD overlay. (b) NOTCH1 d-AAFLG overlay. (c) 2VSM d-GITLGGGS overlay. (d) NDUFA9 d-KYIFG overlay. (e) NOTCH1 d-ASLGS overlay. (f) 2VSM d-PPPPPPPA overlay. (g) NDUFA9 d-SPFEP overlay. (h) NOTCH1 d-RELDP overlay. (i) 2VSM d-APYGPPEP overlay. Cyan indicates L-peptide precursor/reference context, orange indicates designed D-peptide candidates, lavender surfaces indicate local pocket residues, and light gray surfaces indicate receptor context. The retained revision artifacts verify the identities of the displayed candidates and their predicted structures but do not preserve sufficient provenance to reconstruct numerical pose-selection cutoffs or pass/fail counts. These overlays are therefore shown as qualitative, hypothesis-generating structural examples; they are neither quantitatively QC-validated nor experimentally established pose assignments.

### 3.7. Retrospective Auditability and Candidate-Level Provenance

The retrospective provenance audit identified 1,373 retained incidents. Explicit abnormal/failure evidence was present for 1,367/1,373 retained incidents. A corrective action was documented for 10/1,367 detected abnormal incidents; execution was verifiable for 7/10, and a successful post-recovery outcome was verifiable for all seven executed recoveries. Explicit human intervention was documented in 10/1,373 retained incidents.

Across the six predefined provenance fields, mean completeness was 81.88%, median completeness was 83.33%, and the observed range was 50–100%; eight retained incidents contained all six fields. These values characterize the completeness of the retained evidence corpus and are not prospective workflow performance rates.

Candidate-level provenance was more complete than incident-level recovery provenance. All 897 QC-valid sequence-level affinity records could be traced to retained sequence/job inputs and raw affinity outputs. All 110 excluded 2VSM sequences could be traced to the absence of a valid retained affinity output in the retained job mapping, although the underlying cause of the missing outputs could not be reconstructed. Raw sequence-level accounting closed for NDUFA9 (373/373), NOTCH1 (175/175), and 2VSM (459/459 = 349 QC-valid + 110 excluded).

The rank-1 candidates d-VIIPY, d-MIFPY, and d-PLPPIKPR each had complete retained provenance across the audited fields covering source candidate identity, stored D-SMILES, stereochemical validation, raw affinity output, nominal IC50 conversion, final rank, descriptor record, and active figure/table use (3/3 candidates).

The retrospective audit summary is provided in Supplementary Table S5.

## DISCUSSION

The central contribution of LAUGH-Claw is feedback-dependent workflow orchestration and provenance management across a stereochemistry-aware pseudo-mirror workflow for D-peptide prioritization. BoltzGen, RDKit, Boltz2, and deterministic analysis routines perform the scientific calculations; the LLM coordinates transitions between representations and selects subsequent actions from the observed workflow state. It is not a molecular generator, affinity predictor, or independent validator. The workflow connects L-compatible precursor information to chemically explicit D-peptide scoring inputs without retraining a dedicated D-peptide foundation model, while retaining candidate identity, stereochemical representation, scoring context, and provenance. In this study, ‘high-throughput’ denotes automated batch processing of hundreds to thousands of computational hypotheses, without establishing a speed, cost, or resource-efficiency advantage over alternative workflows.

The stereochemical validation addresses representation integrity rather than biological activity. For the three representative rank-1 candidates, independently reconstructed L-peptides were compared with the stored D-peptide SMILES used for affinity scoring. Molecular connectivity was preserved, every defined stereocenter was inverted, and the stored canonical isomeric SMILES matched the independent full-mirror reference for d-VIIPY, d-MIFPY, and d-PLPPIKPR. The respective checks covered 7/7, 6/6, and 9/9 defined stereocenters, including both Cα and Cβ centers of the isoleucine residues in VIIPY. This makes stereochemistry an explicit computational variable rather than a sequence annotation. Studies showing that peptide chirality can alter self-assembly, immunomodulation, and biological function provide context for this methodological choice.[41–43] Broader structure-aware design efforts likewise motivate preserving geometric and mechanistic context.[44–46] These parallels do not validate the specific D-peptide candidates reported here.

The final sequence-level analysis retained 897 QC-valid candidates from 1,007 raw records: 373 for NDUFA9, 175 for NOTCH1, and 349 for 2VSM. At the nominal 1 μM computational prioritization threshold, 235, 3, and 58 unique sequences, respectively, were below the threshold. NDUFA9 showed the greatest fraction of lower predicted nominal IC50 values, NOTCH1 was shifted toward higher values, and 2VSM had a broader distribution. The highest-ranked candidates were d-VIIPY, d-MIFPY, and d-PLPPIKPR, with predicted nominal IC50 estimates of 45.2, 574.2, and 44.8 nM, respectively. These model-derived landscapes support target-specific prioritization rather than an interpretation based solely on one top-ranked peptide; the numerical values are not experimentally measured affinities or evidence of established nanomolar potency.

The ablation findings constrain interpretation of the model outputs. Pseudo-mirror and L-direct conditions produced closely similar mean iPTM values. Random amino-acid controls reduced iPTM for NDUFA9 and NOTCH1, indicating sensitivity of this structural interaction-confidence score to sequence randomization, without establishing a biological recognition mechanism. In contrast, 2VSM retained relatively high iPTM under random-chirality and random-sequence conditions even when successful-run proportions differed. High structural confidence therefore does not establish stronger binding or a superior selection strategy. iPTM should be interpreted together with predicted nominal IC50, successful-run proportions, and predicted pose context. The ablation summaries are descriptive: repeated inputs and unresolved dependence preclude independent-trial inference, and retained diagnostics do not establish the causes of unsuccessful runs.

The evidence for LLM-assisted decision formation is limited but specific. Six retained adaptive-decision events linked an unexpected workflow condition to a recorded corrective next action; two could be explicitly attributed to LLM assistance. The original NDUFA9 parser KeyError preserved a recovery recommendation involving representation inspection, input reformulation, and limited validation before broader execution, but matched execution and successful recovery by the original executing instance could not be verified. A separate revision-era interface-adaptation demonstration retained corrective execution and a successful verifier outcome. The remaining events documented recovery or reconstruction actions without establishing the LLM as the decision-maker. These distinctions prevent the presence of a corrective action from being treated automatically as evidence of autonomous LLM recovery.

A conventional script or workflow manager could reproduce the same recovery behavior if the relevant exception logic were specified in advance. No matched expert-manual, static-workflow, or alternative workflow-manager comparator was available, so the study does not quantify an LLM advantage in speed, reliability, reproducibility, cost, intervention, or recovery. The demonstrated contribution remains feedback-dependent workflow orchestration and provenance management. A future matched comparison should use identical scientific tools, inputs, QC rules, and execution budgets to measure completion rates, intervention requirements, recovery from previously unspecified failures, elapsed time, computational cost, and reproducibility.

The retained candidate inputs, raw affinity outputs, and sequence-level mappings make the 897 QC-valid affinity records traceable, but retrospective auditability is bounded by the artifacts that were preserved. Historical logging was not designed prospectively for root-cause analysis or autonomy benchmarking, and incomplete documentation may undercount human intervention. The audit metrics characterize retained provenance coverage rather than complete workflow behavior. Complete historical end-to-end runtime, total study GPU-hours, and monetary cost could not be reconstructed; historical billing records were not retained. Retained historical timing observations and the separate hardware-specific revision benchmark provide scale context, without resolving these historical evidence gaps.

The retrospective PEPBI benchmark provides limited support for within-target relative ranking but does not validate absolute affinity calibration or D-peptide potency. It used 15 unique natural L-peptide–protein inputs in 7 binding groups and reproduced 10 of 12 within-group experimental peptide orderings. The comparisons share peptide inputs and are not independent validation cases. The absence of a global association between the continuous Boltz2 affinity output and experimental Kd across these heterogeneous systems prevents interpreting the nominal IC50 scale as quantitatively calibrated across targets. Experimental Kd and predicted nominal IC50 are not identical physical quantities, and this L-peptide benchmark supplies no direct experimental validation of the proposed D-peptides. Calibration may also differ across peptide lengths, target classes, and stereochemical representations.

Sequence and physicochemical patterns are descriptive computational observations. The final 2VSM candidates are longer than the five-residue NDUFA9 and NOTCH1 candidates, and library construction was not controlled across targets; cross-target descriptor differences therefore cannot be attributed to target identity alone. Residue enrichments and position-wise hydrophobicity patterns differed among the libraries, whereas global correlations of predicted affinity with molecular weight, LogP, or TPSA were weak. The stride-1 NDUFA9 and NOTCH1 windows also introduce local dependence. The non-overlapping phase sensitivity analysis describes persistence of several NDUFA9 descriptor trends after direct adjacent-window overlap is reduced, while NOTCH1 correlations were less stable across phases. It does not establish independent replication or an inferential biological conclusion.

The nine predicted structures displayed in Figure 6 are illustrative same-pocket L/D pose examples, distinct from the final rank-1 affinity candidates. They provide qualitative structural context, not a resolved binding mode or a quantitative pose-QC result. Their structures and identities were retained, but the numerical contact/overlap thresholds, centroid-distance cutoff, full pose-selection candidate universe, and candidate-level pass/fail records could not be recovered. No thresholds or pass counts are inferred retrospectively. Similarly, the descriptor-based developability analysis places the prioritized candidates in peptide-like chemical space beyond conventional small-molecule Rule-of-5 expectations, but cannot replace experimental stability, solubility, serum stability, permeability, proteolytic-resistance, delivery, or toxicity measurements.

The compact groove-like NDUFA9 interface, extended polar NOTCH1 surface, and viral protein-protein interaction pocket of 2VSM provide structural context for target-dependent model behavior. The calculations do not establish groove geometry, interface polarity, residue complementarity, or conformational constraints as the causal mechanisms underlying the score differences. Flexible and partially disordered interfaces are also difficult to summarize with a single docking or affinity score, and orthogonal biophysical evidence is required before mechanistic interpretation.[47] Biological explanations remain hypotheses to be tested.

Experimental follow-up should test the ranked sequences and structural hypotheses directly. Peptide synthesis and biophysical binding measurements can assess whether target-specific computational ranking corresponds to measurable affinity. Competition assays can examine the proposed interface, while focused sequence substitutions, matched stereochemical controls, mutational studies, and orthogonal structural characterization can test motif and binding-mode hypotheses. Functional assays and experimentally measured developability properties are required before activity or translational relevance is inferred. Replicate computational scoring and controlled orchestration benchmarks would address complementary questions about stability of the prioritization and operational value of the controller.

The results support LAUGH-Claw as a computational prioritization framework that connects a feedback-dependent orchestration layer with domain-specific scientific executors, preserves explicit stereochemical representations, and produces traceable target-specific candidate and pose hypotheses. Its methodological contribution is the integration of workflow state, representation integrity, and provenance across the pseudo-mirror route. The prioritized D-peptides remain experimentally testable hypotheses; their binding, biological activity, and generalization beyond the present systems require direct validation.

## Supporting information

Supplementary Data 1 - Sequence-level results and provenance

## ACKNOWLEDGMENTS

AUTHOR CONTRIBUTIONS

Mingjian Zhang and Yang Wang contributed equally to this work. Mingjian Zhang contributed to methodology, software, analysis, data curation, visualization, and drafting. Yang Wang contributed to conceptualization, methodology, validation, visualization, drafting, and review and editing. Jincen Shuai, Shen Rong, Limin Chen, and Wenqing Xia contributed to investigation, data organization, validation, and manuscript revision. Yanyan Zheng, Min Wu, Yunlong Zhou, and Jianwei Shuai contributed to supervision, resources, project administration, review and editing, and funding acquisition. All authors approved the final manuscript.

## FUNDING

This work is supported by grants from the National Natural Science Foundation of China (U24A2014, 22472042, 82470005), the National Key Research and Development Program of China (2023YFA0915000), the Zhejiang Provincial Natural Science Foundation of China (ZCLTGY24H0901), the Wenzhou Science and Technology Bureau’s Projects (ZY2024002 and GG20250204), and the first affiliated hospital of Wenzhou Medical University.

## COMPETING INTERESTS

The authors report no conflict of interest related to this manuscript.

## DATA AVAILABILITY

The sequence-level results and retained records supporting their reconstruction are provided in Supplementary Data 1 (Supplementary_Data_1_sequence_results.zip), including 1,007 pre-QC records, 897 QC-valid records, job-to-sequence mappings, retained model inputs and affinity outputs, and per-sequence provenance and QC records. File locations, column definitions, and integrity checks are documented in the archive. Reusable workflow examples, YAML templates, and conversion tests are available separately at https://github.com/mingjianzhang20-glitch/Laugh-Claw (code snapshot 5ae8e49).

## STATEMENT ON THE USE OF ARTIFICIAL INTELLIGENCE TOOLS

The computational workflow evaluated in this manuscript uses AI-based biomolecular modeling tools as described in the Methods. Language-polishing and formatting tools were used under author supervision. The authors checked the scientific claims, analyses, references, and conclusions and take responsibility for the integrity and accuracy of the submitted work. The LLM-agent described in this manuscript was used as an orchestration and workflow-coordination layer for task planning, tool execution, artifact tracking, QC filtering, and auditability; it was not used as an independent experimental validator, standalone affinity predictor, or replacement for BoltzGen, RDKit, or Boltz2.

## ETHICS STATEMENT

This study did not involve human participants, human biological materials, identifiable personal data, or animal subjects; ethical approval and informed consent were therefore not required.

## SUPPLEMENTARY MATERIALS

Supporting Information contains Supplementary Tables S2–S6 and Supplementary Figures S1, S2, S5–S9, S13, and S14, including summary results for the retrospective PEPBI benchmark and workflow analyses. Supplementary Data 1 (Supplementary_Data_1_sequence_results.zip) separately provides the complete pre-QC and QC-valid sequence-level affinity libraries, job-to-sequence mappings, retained input and output records, original candidate spreadsheets, and the per-sequence provenance and QC audit. The public repository provides reusable workflow examples as described in Section 2.9.

## Notes

### Competing Interest Statement

The authors have declared no competing interest.

