## Supporting Information for "LAUGH-Claw: An Auditable LLM-Agent Workflow for High-Throughput D-Peptide Candidate Prioritization through a Stereochemistry-Aware Pseudo-Mirror Framework"

Manuscript ICOMPUTING-D-26-01099

**Supplementary Table S2.** Retrospective PEPBI peptide-binding benchmark used to assess the interpretation of Boltz2-derived affinity rankings.

| Benchmark ID | Binding group | PDB | Peptide | Length | Experimental Kd (μM) | Boltz2 affinity_pred_value | Predicted nominal IC50 (μM) |
| --- | --- | --- | --- | --- | --- | --- | --- |
| PEPBI_001 | NbSyn2 - α-synuclein | 2X6M | YEPEA | 5 | 0.365414 | 1.456655 | 28.619006 |
| PEPBI_002 | DD Construct - Pro Peptides | 4BTB | PPPPPPPPP | 9 | 9.8 | -1.026035 | 0.094181 |
| PEPBI_003 | DD Construct - Pro Peptides | 4BTB | PPGPPGPPG | 9 | 143.5 | 0.123943 | 1.33028 |
| PEPBI_004 | SGT2-TPR - Ssa1 Fragment | 5LYN | MEEVD | 5 | 2.95 | 1.041744 | 11.008914 |
| PEPBI_005 | SGT2-TPR - Ssa1 Fragment | 5LYN | PTVEEVD | 7 | 9.04 | 1.250473 | 17.802183 |
| PEPBI_006 | SGT2-TPR - Ssa1 Fragment | 5LYN | SLEEDLNLD | 9 | 1.53 | -0.591449 | 0.256184 |
| PEPBI_007 | PTPA - PP2A Catalytic Subunit | 4NY3 | PDYFL | 5 | 68.2 | 0.267475 | 1.851294 |
| PEPBI_008 | PTPA - PP2A Catalytic Subunit | 4NY3 | TPDYFL | 6 | 49.5 | 0.463562 | 2.907783 |
| PEPBI_009 | PTPA - PP2A Catalytic Subunit | 4NY3 | RTPDYFL | 7 | 40.6 | -0.873355 | 0.133858 |
| PEPBI_010 | PTPA - PP2A Catalytic Subunit | 4NY3 | TRRTPDYFL | 9 | 52.9 | -0.11426 | 0.768671 |
| PEPBI_011 | α-adaptin - Motif Peptide | 1W80 | FEDNFVP | 7 | 20.9 | 1.257319 | 18.085039 |
| PEPBI_012 | TtSlyD - S2 Fragment | 4ODL | WNPKMKPFI | 9 | 21.93 | -0.356235 | 0.440316 |
| PEPBI_013 | TtSlyD - S2 Fragment | 4ODL | WNPKMKP | 7 | 163.4 | 0.128498 | 1.344306 |
| PEPBI_014 | TtSlyD - SlpA Linker | 4ODL | SGLVPRGS | 8 | 133 | 1.312636 | 20.541694 |
| PEPBI_015 | TtSlyD - SlpA Linker | 4ODL | SGLVTRGS | 8 | 130 | 1.260841 | 18.232286 |

Note: Experimental Kd and predicted nominal IC50 are shown together for retrospective ranking comparison and are not treated as equivalent physical quantities. No samples were excluded after Boltz2 prediction. The benchmark comprises 15 unique natural L-peptide–protein inputs in 7 binding groups. Its 12 within-group comparisons reuse peptide inputs and are not independent validation cases; 10/12 ordering agreement provides limited support for within-target relative ranking, not for absolute affinity calibration or D-peptide potency.

#### Supplementary Table S3. Target-specific descriptor-affinity correlations and non-overlapping-window sensitivity analysis.

##### Part A. Target-specific Pearson correlations.

| Target | n | MW Pearson r | LogP Pearson r | TPSA Pearson r |
|---|---|---|---|---|
| NDUFA9 | 373 | -0.5730 | -0.5071 | -0.0554 |
| NOTCH1 | 175 | 0.1278 | -0.1495 | 0.2750 |
| 2VSM | 349 | -0.6780 | 0.0694 | -0.3393 |
| Combined | 897 | 0.0463 | 0.1477 | 0.2876 |

##### Part B. Non-overlapping-window phase sensitivity.

| Target | Descriptor | Median phase r | Minimum phase r | Maximum phase r | phase n |
|---|---|---|---|---|---|
| NDUFA9 | MW | -0.5979 | -0.6396 | -0.4717 | 74–75 |
| NDUFA9 | LogP | -0.5001 | -0.5841 | -0.4535 | 74–75 |
| NDUFA9 | TPSA | -0.0748 | -0.1489 | 0.0250 | 74–75 |
| NOTCH1 | MW | 0.1533 | -0.0197 | 0.2453 | 35 |
| NOTCH1 | LogP | -0.0461 | -0.4530 | 0.2446 | 35 |
| NOTCH1 | TPSA | 0.2724 | 0.0045 | 0.4568 | 35 |

Note: For NDUFA9 and NOTCH1, phases were prespecified using Window_Index modulo 5. This procedure removes direct overlap between successive windows within each phase but does not establish complete statistical independence. No phase was selected according to the observed correlation result. The final QC-valid 2VSM Track B analysis set contains 349 full-length eight-residue candidates derived from directly submitted sequences and was not subjected to this sensitivity analysis. All descriptor summaries in this table use the same descriptor CSV records as Table 3 and Figure 4. The correlations and phase summaries are descriptive computational patterns and are not inferential significance tests or independent biological validation.

#### Supplementary Table S4. Computational performance and provenance summary.

| Evidence | Hardware | Stage | Workload | Wall time | Per-item runtime | Throughput | GPU/device count | Notes |
|---|---|---|---|---|---|---|---|---|
| Historical | GPU model not retained | 2VSM BoltzGen design + inverse-folding + folding | 5,000 candidates | 57.32464 h | 41.274 s/candidate | 87.22 candidates/h | 1 device | Completed retained historical log |
| Historical partial | GPU model not retained | 2VSM Track B Boltz2 | 387 completed jobs | 19.282 h | Median 179.435 s/completed job | 20.07 completed jobs/h | | Historical incomplete run |
| Revision controlled benchmark | NVIDIA GeForce RTX 4090 | Boltz2 | 30 attempted / 30 successful | 0.759287 h | Median 91.114 s/job | 39.51 attempted and successful jobs/h | 1 GPU | Two warm-up jobs excluded; cached model weights; peak sampled GPU memory 8,096 MiB |
| Revision controlled deterministic | Current server | Track B preprocessing | 500 rows | Median 0.418852 s across 3 repetitions | — | — | — | Sorting + D-SMILES + YAML serialization |
| Revision controlled deterministic | Current server | Affinity-output parsing/QC/aggregation | 387 JSON | Median 0.008978 s across 3 repetitions | — | — | — | Archived pre-correction timing only; 350 unique output sequences, distinct from the final 2VSM count of 349 |

**Note:** Historical and revision-era measurements were obtained under different environments and are not interpreted as a direct hardware performance comparison. Complete historical end-to-end runtime, total study GPU-hours, and monetary cost were not recoverable. These measurements provide scale context for automated batch processing of computational hypotheses and do not establish superior computational efficiency, lower cost, or greater reliability.

**Supplementary Table S5. Retrospective auditability and provenance characterization.**

| Metric | Result | Interpretation |
| --- | --- | --- |
| A. Retained incidents | 1373 | Audited evidence corpus |
| Explicit abnormal/failure evidence | 1367/1373 | Record presence, not detection performance |
| Recovery action documented | 10/1367 | Conditional on retained detected abnormal records |
| Recovery execution verified | 7/10 | Conditional on documented recovery action |
| Recovery success verified | 7/7 | Conditional on verified execution |
| Explicit human intervention | 10/1373 | Incidence among retained audited incidents |
| Provenance completeness | Mean 81.88%; median 83.33%; range 50–100%; 6/6 complete n=8 | Six fields defined for this retrospective audit |
| B. NDUFA9 raw accounting | 373/373 | Closed |
| NOTCH1 raw accounting | 175/175 | Closed |
| 2VSM raw accounting | 459/459 | 349 QC-valid + 110 excluded |
| QC-valid sequence-affinity traceability | 897/897 | Retained sequence/job inputs and raw affinity outputs |
| Excluded-record traceability | 110/110 | Reason: no valid retained affinity output |
| Rank-1 full provenance | 3/3 | Complete across eight audited fields |
| C. Adaptive-decision events | 6 | Retained feedback-dependent corrective actions |
| Explicitly LLM-assisted | 2 | Decision-maker attribution supported by retained evidence |
| LLM-assisted with verified execution/outcome | 1 | One revision-era adaptation episode |
| Matched static/manual comparator | No | No quantitative superiority estimate |

Note: These values were reconstructed retrospectively from retained project artifacts and do not constitute a prospective auditability or autonomy benchmark. The two failed aggregate invocations in the revision demonstration shared one adaptation episode and were not counted as independent recovery experiments.

**Supplementary Table S6. Configuration-level ablation success rates and descriptive Wilson 95% intervals.**

| Configuration | Target | Successful | Attempted | Success rate | Wilson 95% interval |
| --- | --- | --- | --- | --- | --- |
| Pseudo-mirror | NDUFA9 | 80 | 200 | 40.0% | 33.46–46.92% |
| Pseudo-mirror | NOTCH1 | 72 | 200 | 36.0% | 29.67–42.86% |
| Pseudo-mirror | 2VSM | 87 | 200 | 43.5% | 36.82–50.43% |
| L-direct | NDUFA9 | 82 | 200 | 41.0% | 34.42–47.92% |
| L-direct | NOTCH1 | 84 | 200 | 42.0% | 35.37–48.93% |
| L-direct | 2VSM | 93 | 200 | 46.5% | 39.72–53.41% |
| Random chirality | NDUFA9 | 76 | 200 | 38.0% | 31.56–44.89% |
| Random chirality | NOTCH1 | 132 | 200 | 66.0% | 59.19–72.21% |
| Random chirality | 2VSM | 69 | 200 | 34.5% | 28.26–41.32% |
| Random amino acid | NDUFA9 | 74 | 200 | 37.0% | 30.61–43.88% |
| Random amino acid | NOTCH1 | 138 | 200 | 69.0% | 62.28–75.00% |
| Random amino acid | 2VSM | 47 | 200 | 23.5% | 18.16–29.84% |

Note: Failure-mode attribution was not recoverable from retained historical diagnostics. The two 2VSM randomized-control cells have later recovered IC50-endpoint exports whose success counts do not correspond to the frozen iPTM-based analysis; the frozen reported values were therefore retained. The later exports contained 137/200 successes for random chirality and 108/200 for random amino acid, compared with the frozen iPTM-based counts of 69/200 and 47/200, respectively. These Wilson intervals are descriptive summaries of the reported success proportions. Repeated inputs occur in some retained ablation runs, and dependence between these inputs has not been resolved; the intervals do not support independent-trial inference.

### SUPPLEMENTARY FIGURES

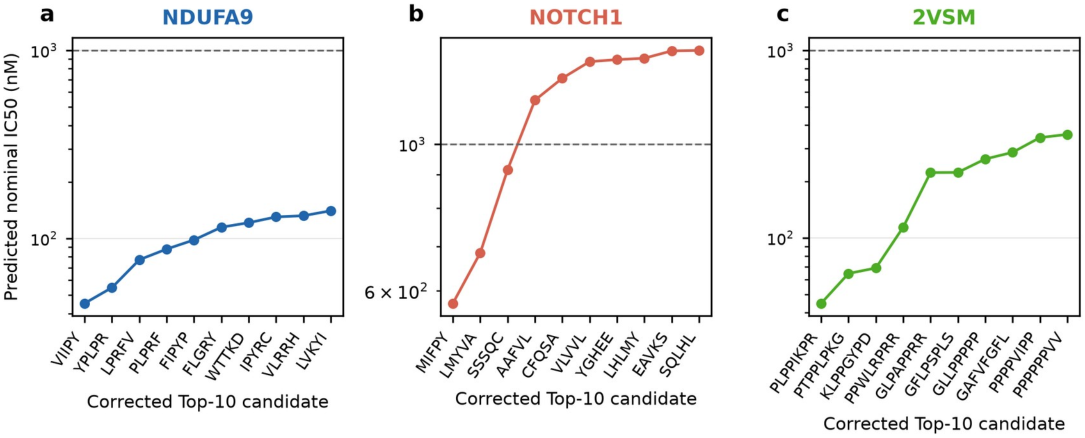


Supplementary Figure S1. Ranked predicted nominal IC50 values for the Top-10 sequence-level candidates. (a) NDUFA9, (b) NOTCH1, and (c) 2VSM. The dashed horizontal line marks the nominal 1 μM (1000 nM) model-output threshold. The plotted values are computational estimates used for prioritization rather than experimentally measured affinities.

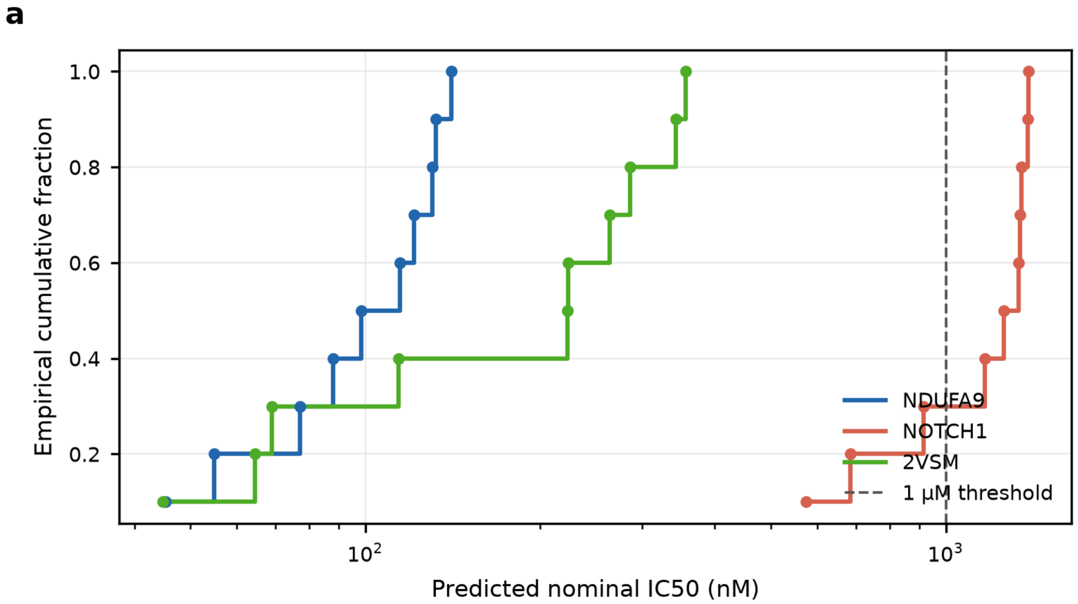


Supplementary Figure S2. Empirical cumulative distributions of predicted nominal IC50 values for the Top-10 sequence-level candidates in NDUFA9, NOTCH1, and 2VSM. The x-axis is log-scaled, and the dashed vertical line marks the nominal 1 μM (1000 nM) model-output threshold.

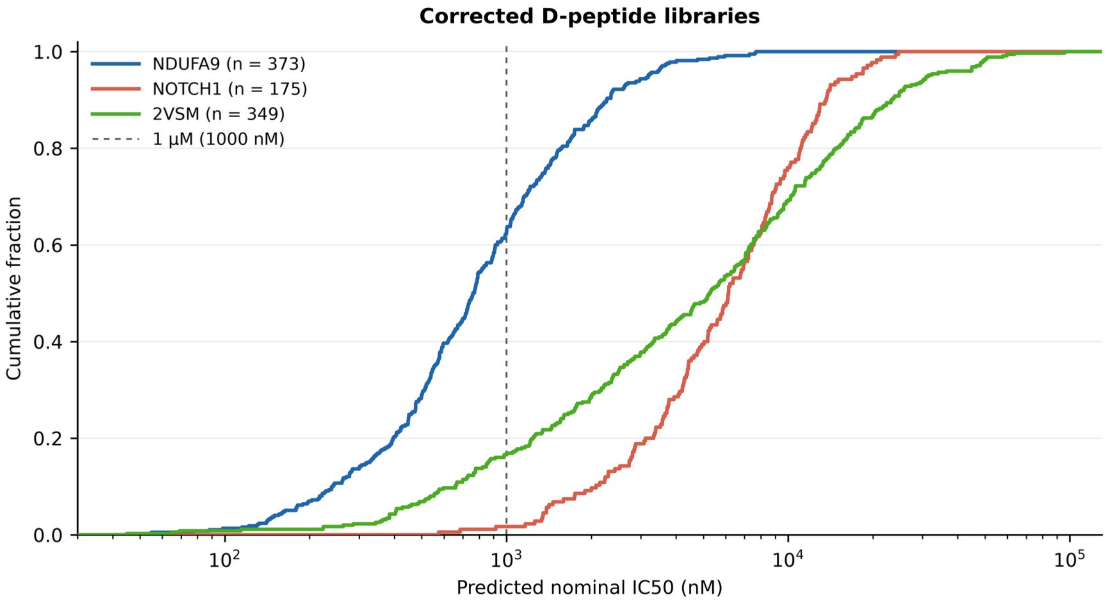


Supplementary Figure S5. Empirical cumulative distributions of predicted nominal IC50 values for the full QC-valid D-peptide libraries. The analysis includes 897 unique target–sequence records: NDUFA9 (n = 373), NOTCH1 (n = 175), and 2VSM (n = 349). Each curve shows the fraction of candidates with predicted nominal IC50 at or below the corresponding x-axis value. The x-axis is logarithmic; the dashed vertical line marks the nominal 1 μM (1000 nM) model-output threshold. These computational estimates are used for relative prioritization and are not experimental affinity measurements.

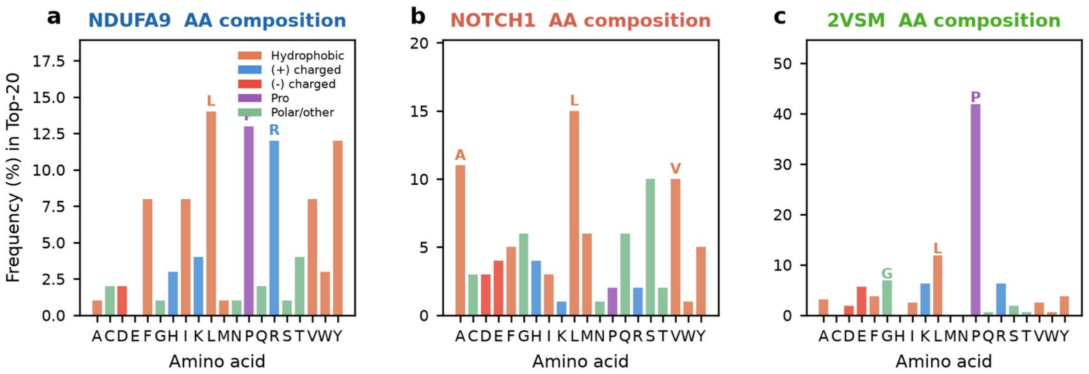


Supplementary Figure S6. Amino-acid composition of the Top-20 prioritized candidates for NDUFA9, NOTCH1, and 2VSM. Bars report residue frequencies within each displayed target-specific subset; colors denote residue property classes.

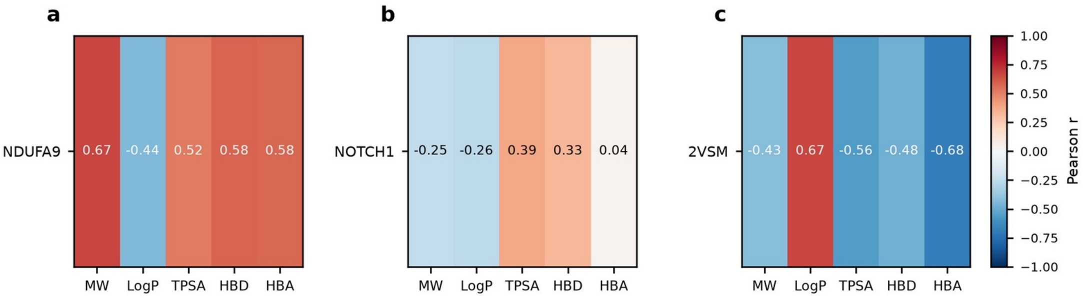


Supplementary Figure S7. Descriptive Pearson correlations between physicochemical descriptors and log10(predicted nominal IC50) within the Top-10 candidates for each target (n = 10 per target). Color represents correlation direction and magnitude. No inferential significance is assigned. These Top-10 descriptive correlations are distinct from the full-library target-specific correlations reported in Figure 4g and Supplementary Table S3.

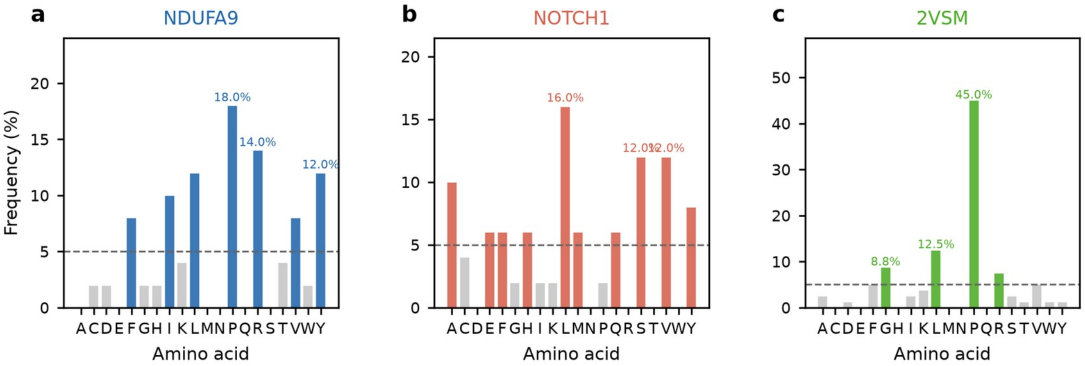


Supplementary Figure S8. Amino-acid frequencies within the Top-10 candidates for NDUFA9, NOTCH1, and 2VSM. For each target, residue counts are divided by the total number of residues in the displayed 10-sequence subset. The dashed 5% line is the uniform one-in-twenty amino-acid reference and is not a library-background enrichment threshold.

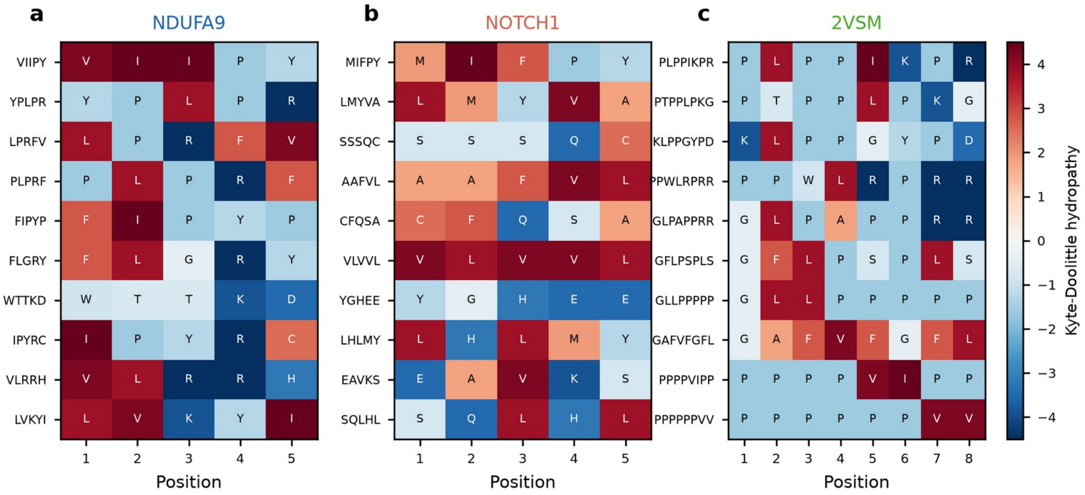


Supplementary Figure S9. Kyte-Doolittle hydropathy patterns across the Top-10 candidate sequences for NDUFA9, NOTCH1, and 2VSM. Rows follow ascending predicted nominal IC50 rank, columns indicate peptide position, cell color encodes the Kyte-Doolittle hydropathy value, and residue letters identify amino-acid identity.

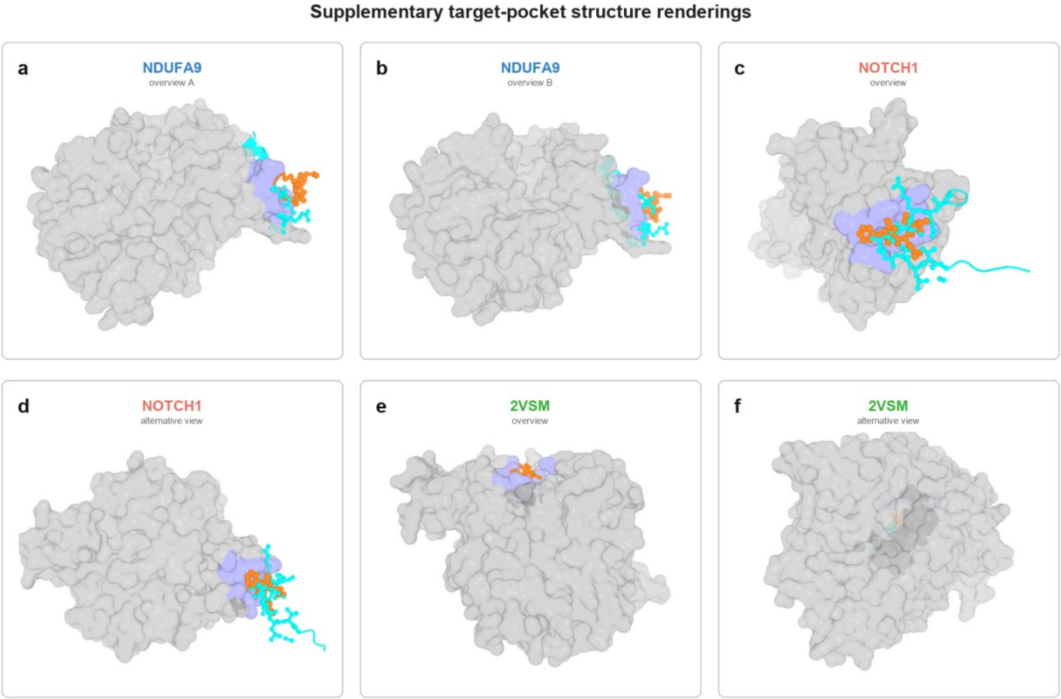



**Supplementary Figure S13.** Additional target-pocket structural renderings. (a) NDUFA9 overview A. (b) NDUFA9 overview B. (c) NOTCH1 overview. (d) NOTCH1 alternative view. (e) 2VSM overview. (f) 2VSM alternative view. Light gray denotes receptor surface, lavender denotes pocket region, cyan denotes L-peptide precursor context where present, and orange denotes an illustrative predicted D-peptide pose.

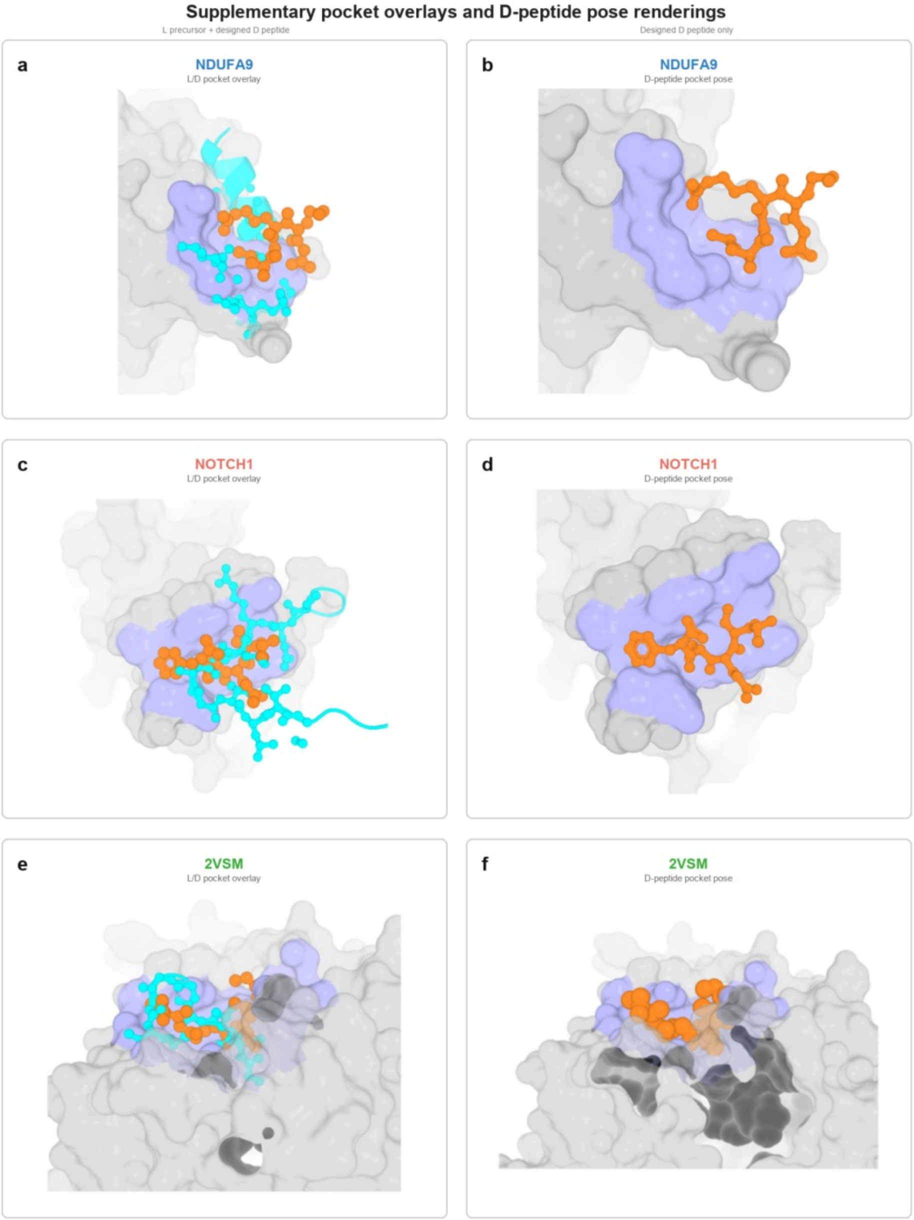


**Supplementary Figure S14.** Illustrative predicted target-pocket poses and L/D overlays. (a, b) NDUFA9 d-LGRMG; (c, d) NOTCH1 d-SSQCF; (e, f) 2VSM d-GITLGGGS. Panels a, c, and e show L/D overlays; panels b, d, and f show predicted D-peptide poses alone. Cyan indicates L-peptide precursor context, orange indicates predicted D-peptide pose, lavender indicates pocket region, and light gray indicates receptor surface. These examples are distinct from the rank-1 affinity candidates in Tables 1 and 3. Historical contact/overlap thresholds, centroid-distance cutoff, complete candidate universe, and pass/fail records could not be recovered; these predicted examples are not quantitatively QC-validated or experimentally established pose assignments.
