## Supplementary Data 1 - Sequence-level results and provenance for "LAUGH-Claw: An Auditable LLM-Agent Workflow for High-Throughput D-Peptide Candidate Prioritization through a Stereochemistry-Aware Pseudo-Mirror Framework": README.txt

Supplementary Data 1
Sequence-level affinity results and retained reconstruction records

This archive supports the sequence-level candidate accounting and affinity
rankings reported in LAUGH-Claw. It contains existing frozen records. No model
was run and no descriptor or scientific statistic was recalculated to prepare it.

DATA
data/sequence_library_pre_qc.csv: 1,007 unique target/sequence records before
sequence-level affinity QC (373 NDUFA9, 175 NOTCH1, 459 2VSM). This is a
pre-QC result library, not 1,007 independent model jobs or experimental measurements.
data/sequence_library_qc.csv: the 897 retained records (373, 175, 349).
data/final_corrected_data_check.csv: the retained three-target control summary.
The 110 excluded sequences are in 2VSM and have no valid affinity output in
the retained job mapping and archive. They are not the same counting unit as
the 116 submitted jobs with no retained affinity output.

LIBRARY COLUMNS
d_sequence: retained sequence string; lowercase is preserved from the source.
ic50_nM: stored predicted nominal IC50 in nM, not an experimental measurement.
log10_ic50: stored log10 of nominal IC50 in nM; this differs by 3 from the
raw affinity_pred_value convention expressed in micromolar units.
target: NDUFA9, NOTCH1, or 2VSM.
rank and peptide_id: retained within-target ordering and identifiers. The
pre-QC table retains rank labels for missing-score rows; those labels are
not valid affinity rankings. Use the QC table for ranked affinity analysis.
Blank affinity cells remain blank; no missing value has been imputed.

PROVENANCE AND ORIGINAL RECORDS
provenance/*_job_map.csv: three 500-row mappings of job index, retained
sequence, primary affinity_pred_value, stored nominal IC50, and input/output
file locations. All 1,500 referenced YAML inputs are included under records/.
All 1,384 referenced raw affinity JSON outputs are included (498 NDUFA9,
499 NOTCH1, 387 2VSM). Empty output references reflect retained missing-output
records, not files silently omitted from this package. Their detailed failure
mechanisms are not reconstructed here. For 2VSM, these are the direct mixed
8/9-mer Track B jobs. The exploratory 5-mer Track A is not part of the final
sequence-level library and is not included as an additional library contribution.

provenance/candidate_sequence_evidence.csv: 1,007 retained sequence-level
audit rows linking each sequence to source-candidate row, all associated job
indices, representative YAML/JSON, QC reason and recorded ranking.
source_tables/: the three original candidate spreadsheets referenced by that
audit. source_candidate_row and map_row retain their existing one-based file
row numbering, including the header row. The candidate spreadsheets are source
records, not replacement final affinity libraries or authoritative Table 3 exports.

SCRIPT ROLES AND LIMITS
The public repository https://github.com/mingjianzhang20-glitch/Laugh-Claw
(code snapshot 5ae8e490f1f822bffed556ea436357a18e2f2faf) supplies reusable
workflow examples, templates, and conversion tests. Those examples are not
the exact original scripts that reconstructed this manuscript dataset.
The complete original reconstruction script has not been recovered. The
retained mappings, original inputs and raw outputs are provided here to make
the recorded sequence-to-score associations inspectable.
verify_records.py was newly written for this revision. It uses Python 3 standard
library only and checks archive integrity, counts, QC subset identity, mapped
raw fields, and correspondence of stored sequence-level/job-level values.
Run: python3 verify_records.py
It does not run Boltz/Boltz2/RDKit, reinterpret SMILES, recompute affinity,
reaggregate minima, or recalculate descriptor/benchmark statistics. Sequence
identity assignments are inherited from the retained corrected mapping; this
utility is not a new molecular identity or stereochemical validation.

PACKAGING TRANSFORMATIONS
The obsolete deltaG_kcal_mol column is omitted from both distributed library
exports. All remaining data values and row order are preserved as strings.
Path columns in job maps and the evidence table are relocated to package-relative
paths. Source file hashes and the exact affected columns are recorded in manifest.json.
Unmodified YAML, JSON and XLSX files retain their original bytes. Original files
in the authors' project were not overwritten. No old 898-row library or earlier
intermediate reconciliation table is included.
manifest.json inventories every payload file, its role, distributed hash,
source hash and transformation. SHA256SUMS covers the manifest and all payload
files; it excludes itself to avoid a circular checksum. README.txt and the new
verification utility are identified as newly authored rather than historical records.

SCOPE
This archive supplies sequence-level affinity data and their retained source
records. It does not claim to be a complete historical software environment,
all manuscript figure-generation code, numerical pose-QC records, or the
unrecovered original bootstrap implementation. It does not add experimental
binding evidence or interpret binder probability as continuous affinity.
