## Supplementary Data 1 - Sequence-level results and provenance for "LAUGH-Claw: An Auditable LLM-Agent Workflow for High-Throughput D-Peptide Candidate Prioritization through a Stereochemistry-Aware Pseudo-Mirror Framework": ndufa9_00241.yaml

```
version: 1
sequences:
  - protein:
      id: A
      sequence: DPVITNPDAKLSVQDTQVK
  - ligand:
      id: B
      smiles: CC(C)C[C@@H](N)C(=O)NCC(=O)N[C@H](Cc1ccccc1)C(=O)N[C@H](CCCCN)C(=O)N[C@@H](C(=O)O)[C@H](C)O
properties:
  - affinity:
      binder: B
```
