## Supplementary Data 1 - Sequence-level results and provenance for "LAUGH-Claw: An Auditable LLM-Agent Workflow for High-Throughput D-Peptide Candidate Prioritization through a Stereochemistry-Aware Pseudo-Mirror Framework": verify_records.py

```
#!/usr/bin/env python3
"""Current-revision, read-only validation utility; NOT a historical generator.

Uses Python 3 standard library only. Does not invoke models, RDKit, conversions,
descriptor calculations, aggregation, correlation analysis, or inference.
Run from any directory: python3 /path/to/package/verify_records.py
"""
from pathlib import Path
import collections
import csv
import hashlib
import json
import math
import sys


ROOT = Path(__file__).resolve().parent
EXPECTED_RAW = {"NDUFA9": 373, "NOTCH1": 175, "2VSM": 459}
EXPECTED_QC = {"NDUFA9": 373, "NOTCH1": 175, "2VSM": 349}
EXPECTED_JOBS = {"NDUFA9": 498, "NOTCH1": 499, "2VSM": 387}
JOB_MAPS = {
    "NDUFA9": "provenance/ndufa9_job_map.csv",
    "NOTCH1": "provenance/notch1_job_map.csv",
    "2VSM": "provenance/2vsm_job_map.csv",
}


def require(condition, message):
    if not condition:
        raise ValueError(message)


def local_path(value):
    require(bool(value), "An expected package path is empty")
    p = Path(value)
    require(not p.is_absolute() and ".." not in p.parts,
            "Non-portable package path: " + value)
    result = ROOT / p
    require(result.is_file(), "Missing referenced file: " + value)
    return result


def digest(path):
    h = hashlib.sha256()
    with path.open("rb") as stream:
        for block in iter(lambda: stream.read(1024 * 1024), b""):
            h.update(block)
    return h.hexdigest()


def table(relative):
    with local_path(relative).open(encoding="utf-8-sig", newline="") as stream:
        reader = csv.DictReader(stream)
        rows = list(reader)
        return reader.fieldnames, rows


def same_number(left, right):
    try:
        a, b = float(left), float(right)
        return math.isfinite(a) and math.isfinite(b) and math.isclose(
            a, b, rel_tol=1e-12, abs_tol=1e-12)
    except (TypeError, ValueError):
        return False


def main():
    manifest = json.loads(local_path("manifest.json").read_text(encoding="utf-8"))
    entries = manifest["files"]
    require(len(entries) == len({e["path"] for e in entries}), "Duplicate manifest paths")
    for entry in entries:
        path = local_path(entry["path"])
        require(path.stat().st_size == entry["bytes"], "Size mismatch: " + entry["path"])
        require(digest(path) == entry["sha256"], "Hash mismatch: " + entry["path"])
    checksum_paths = set()
    for line in local_path("SHA256SUMS").read_text(encoding="utf-8").splitlines():
        expected, relative = line.split("  ", 1)
        require(relative not in checksum_paths, "Duplicate checksum entry")
        checksum_paths.add(relative)
        require(digest(local_path(relative)) == expected, "Checksum failure: " + relative)
    expected_paths = {e["path"] for e in entries} | {"manifest.json", "SHA256SUMS"}
    actual_paths = {str(p.relative_to(ROOT)) for p in ROOT.rglob("*") if p.is_file()}
    require(actual_paths == expected_paths, "Package inventory differs from manifest")
    require(checksum_paths == expected_paths - {"SHA256SUMS"}, "Checksum coverage mismatch")

    raw_header, raw = table("data/sequence_library_pre_qc.csv")
    qc_header, qc = table("data/sequence_library_qc.csv")
    require(raw_header == qc_header, "Library columns differ")
    require("deltaG_kcal_mol" not in raw_header, "Deprecated deltaG column found")
    key = lambda r: (r["target"], r["d_sequence"].upper())
    raw_by_key, qc_by_key = ({key(r): r for r in records} for records in (raw, qc))
    require(len(raw) == len(raw_by_key) == 1007, "Raw sequence count/duplicate error")
    require(len(qc) == len(qc_by_key) == 897, "QC sequence count/duplicate error")
    require(dict(collections.Counter(r["target"] for r in raw)) == EXPECTED_RAW, "Raw target counts")
    require(dict(collections.Counter(r["target"] for r in qc)) == EXPECTED_QC, "QC target counts")
    for records, name in ((raw, "pre-QC"), (qc, "QC")):
        require(len({r["peptide_id"] for r in records}) == len(records), name + " duplicate ID")
        require(len({(r["target"], r["rank"]) for r in records}) == len(records), name + " duplicate rank")
    for k, record in qc_by_key.items():
        require(raw_by_key.get(k) == record, "QC row not identical to pre-QC: " + str(k))
        require(math.isfinite(float(record["ic50_nM"])) and float(record["ic50_nM"]) > 0,
                "Invalid retained IC50: " + str(k))
    excluded = set(raw_by_key) - set(qc_by_key)
    require(len(excluded) == 110 and all(k[0] == "2VSM" for k in excluded), "Excluded set mismatch")
    require(all(raw_by_key[k]["ic50_nM"] == "" for k in excluded), "Excluded score is not empty")

    jobs_by_target = {}
    job_by_key = {}
    yaml_paths, json_paths = set(), set()
    for target, relative in JOB_MAPS.items():
        _, jobs = table(relative)
        require(len(jobs) == 500 and len({j["job_index"] for j in jobs}) == 500,
                "Job count/index mismatch: " + target)
        require({j["d_sequence"].upper() for j in jobs} ==
                {k[1] for k in raw_by_key if k[0] == target}, "Job/sequence set mismatch: " + target)
        raw_field = "raw_affinity_json" if target == "2VSM" else "affinity_json"
        present = 0
        for job in jobs:
            local_path(job["yaml_file"])
            yaml_paths.add(job["yaml_file"])
            job_by_key[(target, job["job_index"])] = job
            if job[raw_field]:
                record = json.loads(local_path(job[raw_field]).read_text(encoding="utf-8"))
                require(same_number(job["affinity_pred_value"], record["affinity_pred_value"]),
                        "Raw JSON primary affinity field mismatch: " + target + "/" + job["job_index"])
                require(bool(job["ic50_nM"]), "JSON-backed job has empty stored IC50")
                json_paths.add(job[raw_field])
                present += 1
            else:
                require(job["affinity_pred_value"] == job["ic50_nM"] == "",
                        "Missing-output job contains a score")
        require(present == EXPECTED_JOBS[target], "Available JSON count mismatch: " + target)
        jobs_by_target[target] = jobs
    require(len(yaml_paths) == 1500 and len(json_paths) == 1384, "Input/output inventory mismatch")
    for (target, sequence), record in qc_by_key.items():
        matches = [j for j in jobs_by_target[target]
                   if j["d_sequence"].upper() == sequence and same_number(j["ic50_nM"], record["ic50_nM"])]
        require(bool(matches), "No existing same-sequence job score matches QC: " + target + "/" + sequence)

    _, evidence = table("provenance/candidate_sequence_evidence.csv")
    require(len(evidence) == 1007, "Sequence evidence count mismatch")
    evidence_keys = {(r["target"], r["sequence"].upper()) for r in evidence}
    require(len(evidence_keys) == 1007 and evidence_keys == set(raw_by_key), "Evidence/library keys mismatch")
    source_tables = set()
    for record in evidence:
        k = (record["target"], record["sequence"].upper())
        valid = k in qc_by_key
        require(record["qc_valid"] == str(valid), "Evidence QC flag mismatch")
        for field in ("source_candidate_file", "map_file", "representative_yaml", "raw_library", "final_library"):
            local_path(record[field])
        source_tables.add(record["source_candidate_file"])
        require(record["map_file"] == JOB_MAPS[k[0]], "Evidence job-map path mismatch")
        row_number = int(record["map_row"])
        jobs = jobs_by_target[k[0]]
        require(2 <= row_number <= len(jobs) + 1, "Out-of-range map_row")
        job = jobs[row_number - 2]
        require(job["d_sequence"].upper() == k[1], "Evidence representative job sequence mismatch")
        require(job["yaml_file"] == record["representative_yaml"], "Representative YAML mismatch")
        indices = record["all_job_indices"].split(";")
        expected_indices = {j["job_index"] for j in jobs if j["d_sequence"].upper() == k[1]}
        require(set(indices) == expected_indices, "Evidence all_job_indices mismatch")
        raw_field = "raw_affinity_json" if k[0] == "2VSM" else "affinity_json"
        require(job[raw_field] == record["raw_affinity_output"], "Representative raw JSON mismatch")
        if valid:
            local_path(record["raw_affinity_output"])
            require(record["qc_reason"] == "FINITE_POSITIVE_AFFINITY", "Unexpected valid QC reason")
            require(same_number(record["ic50_nM"], qc_by_key[k]["ic50_nM"]), "Evidence IC50 mismatch")
            require(same_number(record["ic50_nM"], job["ic50_nM"]), "Representative job IC50 mismatch")
            require(record["corrected_rank"] == qc_by_key[k]["rank"], "Evidence rank mismatch")
        else:
            require(record["qc_reason"] == "NO_VALID_AFFINITY_OUTPUT_IN_RETAINED_JOB_MAP_AND_ARCHIVE",
                    "Unexpected excluded QC reason")
            require(record["ic50_nM"] == record["corrected_rank"] == record["raw_affinity_output"] == "",
                    "Excluded sequence evidence contains scored result")
    require(len(source_tables) == 3, "Source XLSX count mismatch")

    _, summary = table("data/final_corrected_data_check.csv")
    require(len(summary) == 3, "Summary row count mismatch")
    for record in summary:
        target = record["target"]
        require(int(record["raw_count"]) == EXPECTED_RAW[target], "Summary raw count mismatch")
        require(int(record["qc_valid_count"]) == EXPECTED_QC[target], "Summary QC count mismatch")
        require(int(record["nan_count"]) == sum(k[0] == target for k in excluded), "Summary missing count mismatch")
        first = next(r for r in qc if r["target"] == target and r["rank"] == "1")
        require(record["rank1_sequence"] == first["d_sequence"], "Summary rank-1 identity mismatch")
        require(same_number(record["rank1_ic50_nM"], first["ic50_nM"]), "Summary rank-1 value mismatch")

    result = {
        "status": "PASS", "utility_role": "Current-revision read-only validation, not historical generation",
        "manifest_payload_files": len(entries), "total_package_files": len(actual_paths),
        "sha256_checked_files": len(checksum_paths), "pre_qc_sequence_rows": 1007,
        "qc_sequence_rows": 897, "excluded_sequences": 110,
        "target_pre_qc_counts": EXPECTED_RAW, "target_qc_counts": EXPECTED_QC,
        "submitted_jobs": 1500, "yaml_files": len(yaml_paths), "raw_affinity_json_files": len(json_paths),
        "missing_job_outputs": 116, "source_candidate_xlsx_files": len(source_tables),
        "sequence_evidence_rows": len(evidence), "same_sequence_stored_job_score_matches": 897,
        "numeric_comparison_tolerance": "relative 1e-12; absolute 1e-12; serialization comparison only",
        "scientific_results_recalculated": False,
    }
    print(json.dumps(result, indent=2))


if __name__ == "__main__":
    try:
        main()
    except Exception as exc:
        print("VALIDATION FAILED: " + str(exc), file=sys.stderr)
        sys.exit(1)
```
